# A Hybrid Explainable Strategy for Significant Genetic Feature Mining and Cancer Classification via Transformer Autoencoder, Spectral Clustering, and Ensemble Classification for a High-Dimensional Transcriptomic Profile

**DOI:** 10.64898/2026.12.19.775433

**Authors:** Atikul Islam, Kalyani Mali, Sharan Gayathrinathan, Brian I. Grajeda, Saurav Mallik

**Affiliations:** Dept. of Computer Science and Engineering, University of Kalyani, West Bengal, India; Dept. of Computer Science and Engineering, Chhatrapati Shivaji Maharaj University, Navi Mumbai 410221, India; Dept. of Biological Sciences, University of Texas at El Paso, El Paso, TX 79968, USA; Dept. of Environmental Health, Harvard T H Chan School of Public Health, Boston, MA 02115, USA

## Abstract

High dimensional gene expression data suffer from the curse of dimensionality, redundant features, and complex nonlinear relationships among biological variables. In this manuscript, we propose a hybrid approach based on Relief-based Weighted Mutual Dependency (RLWMD), Genetic Algorithm (GA), Particle Swarm Optimization (PSO), and Grey Wolf Optimization (GWO) for robust feature selection. We adopt a consensus voting scheme to identify the most informative biomarkers from multiple optimization perspectives, and then use SHAP-based ranking to further select biologically relevant genes. We also use a Transformer Autoencoder to learn compact latent representations of the selected features, followed by Ensemble Spectral Clustering to reveal intrinsic data structures. In the end, an ensemble classifier is used that combines Random Forest and XGBoost models to achieve disease classification. Evaluation of experimental results in a high-dimensional gene expression dataset containing 20,531 genes and 801 samples demonstrates that the proposed framework achieves better clustering and classification performance than existing machine learning methods. SHAP and LIME, which are Explainable Artificial Intelligence (XAI) methods, are used to interpret the predictions of the model globally and locally. The proposed framework demonstrates improved accuracy, cluster separability, and biomarker discovery ability, making it a promising tool for precision medicine and cancer diagnosis.

## 1 Introduction

expression profiling techniques have become an essential approach to biomedical research, facilitating the discovery of disease-related biomarkers, gaining insight into the molecular process, and applying precision medicine methods. Methods like microarray or RNA sequencing allow obtaining very large gene expression data sets, which consist of tens of thousands of genes but only a small number of instances. In spite of the huge potential for discovery provided by the gene expression data, the high dimensionality-small sample size problem causes serious problems [1, 2]. The preprocessing phase is considered one of the vital steps in machine learning and data mining projects, specifically when working on complex biomedical datasets. Indeed, raw data sets usually suffer from several factors such as missing values, inconsistent data, and differences in feature scales, all of which can negatively impact the effectiveness of classifiers and clusters. Hence, an efficient preprocessing methodology is necessary in order to improve dataset quality, enhance generalization capabilities, and lower computing costs. Previous studies have proven the positive effect of preprocessing tools on the robustness and accuracy of intelligent systems, as they help get rid of noise and achieve consistent data [3, 4]. Missing value elimination, normalization, and Synthetic Minority Over-sampling Technique (SMOTE) are major parts of preprocessing steps. First, missing values were eliminated to get rid of incomplete samples and biased training results. Then, normalization was used in order to make features uniform across the same scale. Lastly, SMOTE was utilized to solve the problem of imbalance among classes, where artificial samples were created for each minority class. Recent literature indicates the efficiency of using normalization together with SMOTE for achieving a higher classification effectiveness in high-dimensional and imbalanced datasets related to healthcare, bioinformatics, and pattern recognition fields [5, 6].

Feature selection is one of the key steps involved in high-dimensional data mining, with the objective of finding the best features and removing irrelevant and redundant features. In many applications like bioinformatics, gene expression studies, and diagnosis of diseases, there are thousands of features but few data points, which results in higher complexity and poor classifier performance. The traditional algorithms used for feature selection often fail to find the optimal trade-off between exploration and exploitation within the large search space. As a result, hybrid approaches have become increasingly popular because of their efficiency in finding optimal feature subsets and better prediction performance [7, 8]. A hybrid feature selection framework which combines the concepts of RLWMD, Genetic Algorithm (GA), Particle Swarm Optimization (PSO), and Grey Wolf Optimization (GWO) is applied to improve the efficiency of feature selection. Firstly, RLWMD method is used for reduction and extraction of discriminative features using their weighted distances. Further, GA applies evolutionary techniques such as crossover and mutation to find good combinations of features. Moreover, the PSO algorithm contributes to finding solutions using particle learning and GWO optimizes the process using their leadership behavior and hunting characteristics. In addition, the hybridization of these optimization techniques balances both exploration and exploitation phases of the process in order to extract an informative and compact set of features. It has been proven in recent research works that hybridizations of different algorithms are significantly superior to single feature selection algorithms regarding classification performance [9–12].

The technique of assigning weights to feature importance is of paramount importance in recognizing the relevance of features in the task of building models. The feature selection techniques that have been employed previously tend to make use of one technique to rank the features in question. Such an approach can be limiting since the result produced will be biased towards the technique used for the analysis. Consensus feature importance weighting comes in handy when there are several feature selection techniques used to rank the features. In other words, the idea here is to leverage multiple views when assessing features [13, 14]. Under the consensus feature importance weighting approach, the weights of features are determined according to the relevance of features. The important features will get higher weight values than those of less relevant features. Such an approach will enhance the ability of discriminating features and improve model interpretability, as well as classification and generalization accuracy. Consensus feature weighting is considered more powerful than feature ranking in identifying important features for biomedical data [15, 16]. Another important limitation of current feature selection methods is their limited interpretability. Most existing optimization-based approaches select genes solely based on statistical or optimization criteria, without explicitly explaining why particular genes contribute to model predictions. With the emergence of Explainable Artificial Intelligence (XAI), Shapley Additive exPlanations (SHAP) has become one of the most effective methods for estimating feature importance and interpreting machine learning predictions. SHAP enables biologically meaningful ranking of selected genes and enhances model transparency, making it particularly valuable for clinical decision support systems. Recent biomedical studies have successfully combined SHAP with deep learning and feature selection to improve both predictive performance and interpretability [17]. Deep learning’s ability to autonomously learn nonlinear feature representations has further revolutionized the interpretation of high-dimensional biological data. Transformer-based models are one of the most successful contemporary frameworks for modeling long-range relationships in transcriptomic and genomic data. Recent studies have shown that transformer topologies outperform traditional neural networks in learning robust latent representations from large-scale omics datasets and capturing complex gene relationships. When combined with autoencoders, transformer models can effectively reduce dimensionality while retaining physiologically important information, making them suitable for subsequent grouping and classification tasks [18]. Clustering attempts to classify disease types and to discover novel biological features using unlabeled expression data. For non-linear and multidimensional data, traditional clustering methods such as K-means and hierarchical methods are often not enough and unstable. Spectral clustering can solve the challenges of data complexity and nonlinearity by using graph-based methods to structure data. Ensemble spectral clustering can improve reliability by combining multiple clustering results. Spectral clustering combined with autoencoders for feature learning has shown promise in providing meaningful improvements in the quality of clustering of high-dimensional biological data [19]. The individual components of biomedical data analysis have been improved recently, but most of the existing frameworks focus on either feature selection, clustering, or classification independently. Few studies simultaneously incorporate hybrid metaheuristic optimization, explainable feature ranking, transformer-based representation learning, ensemble spectral clustering, and explainable ensemble classification into a unified end-to-end framework. Moreover, consensus mechanisms that incorporate multiple optimization algorithms effectively are still largely unexplored, especially for gene expression datasets [20].

To overcome these challenges, this study proposes a novel hybrid explainable feature selection and deep learning framework for high-dimensional gene expression analysis. As shown in the proposed workflow, the raw gene expression data are first subjected to extensive pre-processing steps such as missing value treatment, normalization, and Synthetic Minority Oversampling Technique (SMOTE) to overcome the class imbalance problem. Then a hybrid feature selection framework is established based on RLWMD, Genetic Algorithm (GA) and Particle Swarm Optimization (PSO), and the candidate feature subsets are further optimized by Gray Wolf Optimizer (GWO). The selected subsets are combined with a Consensus Feature Voting strategy to improve the stability and robustness of features, which combines union, intersection and weighted feature importance. Then, SHAP-based ranking is applied to select the most influential genes, and finally, a Transformer Autoencoder learns compact latent representations. Ensemble Spectral Clustering is used to cluster the learned representations. The clustering quality is evaluated by the Silhouette Coefficient and Davies-Bouldin Index. Finally, an ensemble classifier of XGBoost, Random Forest, and Transformer networks is employed for disease prediction. SHAP and LIME provide transparent explanations for the final predictions to improve model interpretability and enable trustworthy biomedical decision-making.

## 2 Literature Review

High-dimensional gene expression data may provide useful information for disease diagnosis, cancer classification, biomarker discovery, and molecular subtype identification. However, the number of genes is often much larger than the number of available biological samples. This leads to a high-dimensional low-sample-size learning problem. Irrelevant, redundant, noisy, and highly correlated genes can increase computational complexity and the risk of overfitting while decreasing the generalization ability of machine-learning models. Thus, efficient feature selection is an important step in the analysis of gene-expression data. [21] performed a systematic mapping study of feature-selection research in the analysis of gene expression in microarrays, emphasizing the significance of reducing dimensionality and retaining informative genes. Their analysis of 108 studies also revealed the prevalence of evolutionary and optimization-based approaches for feature selection. [22] carried out a systematic review on feature selection approaches for cancer classification by employing gene expression microarray data. Their work involved the classification of available approaches according to feature selection approaches, classification techniques, dataset types, and evaluation metrics. It was observed that hybrid feature selection approaches form one of the important directions of research, owing to the increasing importance of the use of various feature selection approaches to increase the efficiency of classification. The review also revealed the large variety of approaches available and the lack of a universally superior feature selection approach in gene expression classification. [23] presented a method named Robust Fisher Score (RFish) for selecting genes from high-dimensional gene expression data in classification. The RFish method combines the concept of robust statistics with greedy search and LASSO for removing redundant features. Experiments conducted on the publicly available gene expression data revealed superior performance as compared to other existing feature selection techniques. But RFish is a filter-type method and depends only on statistics of features. [24] In recent times, the Run Length Weighted Mean Difference (RLWMD) technique has been developed as an efficient filtering approach for the selection of features in high-dimensional biomedical binary classification problems. This paper uses RLWMD on five gene expression datasets and compares it with other well-known techniques such as Fisher score, signal-to-noise ratio, Wilcoxon ranking, proportional overlapping score, mRMR, and FSAER. The authors point out that the classical filter techniques use global statistics to describe each feature, and therefore, they may ignore the additional information about the structure that exists in high-dimensional gene expression datasets. RLWMD is especially applicable in this context since it offers a mechanism for ranking features efficiently. [25] Various Meta-heuristic Algorithms like GA (Genetic Algorithm), PSO (Particle Swarm Optimization), and GWO (Grey Wolf Optimizer) have been investigated to overcome some shortcomings of traditional filters. It has become possible for these techniques to effectively explore large feature spaces and select relevant feature combinations rather than selecting each feature independently. On the other hand, various meta-heuristic algorithms could result in distinct feature subsets owing to the differences in search behavior and the exploration/exploitation balance. [26] This issue becomes the reason for applying several feature selection algorithms as well as consensus criteria. A recently performed bio-inspired feature selection approach examined the results of four optimization algorithms, such as GA, GWO, Bat Algorithm, and PSO, after which the selected features were merged. There were two possible approaches considered: the first was union, where the features selected by any of the algorithms were kept and weighted by their selection count, and the second was intersection, in which only the features selected by all algorithms were kept. This paper provides an example of an important concept for the proposed study: consensus of independent feature selection algorithms is also a sign of the importance of the selected features. [27] followed this same line of research in using a hybrid approach in their ensemble framework with consensus-based feature selection. It seems from their findings that combining different methods of feature selection could help discover not only converging but also complementary relationships between features. However, they also show the relevance of combining feature selection with the ensemble technique itself, rather than evaluating the selected set of features separately from the learning task.

However, all these techniques of consensus have so far been mostly used for clinical prediction or even general machine-learning problems without focusing on the specific domain of genomics. [28] The deep-learning approach offers another promising direction for analysis of high-dimensional biological data. Contemporary approaches use a variety of deep learning frameworks that enable the extraction of complex non-linear information hierarchies from complicated biomedical data. A transformer-based network is especially interesting due to its attention mechanism, which enables the modeling of relations between distant input features. In NeuroNetFusion, several representations were combined together prior to feature selection based on GA, and it was shown that combining heterogeneous representations with the optimization process improves biomedical signal classification. In particular, the authors explicitly point out the issues of high dimensionality, non-linearity, and interpretability of biomedical classification.

### 2.1 Research Gap and Motivation

Previous studies have advanced feature selection and machine learning for biomedical data, but most address individual tasks such as feature selection, clustering, classification, or explanation separately. The proposed framework integrates these tasks, as summarized in Table 1.

**Table 1.** Comparison of existing studies with the proposed framework.

|  | **Feature engineering** |  |  |  | **Modeling and interpretability** |  |  |  |  |
| **Study** | **Applica-tion / Dataset** | **Feature Selection** | **Optimiza-tion** | **Consensus FS** | **SHAP-based Ranking** | **Deep Learning** | **Clustering** | **Ensemble Classifi-cation** | **SHAP/ LIME Expla-nation** |
|---|---|---|---|---|---|---|---|---|---|
| Alhenawi *et al.* [22] | Gene-expression microarray / cancer | Filter, wrapper, embedded, hybrid | Limited | × | × | × | × | ✓ | × |
| Vahmiyan *et al.* [21] | Microarray gene-expression | Various FS methods | Evolu-tionary methods | × | × | × | × | ✓ | × |
| Hamraz *et al.* [23] [3] | Functional genomics | Robust Fisher Score + LASSO | × | × | × | × | × | ✓ | × |
| Aldah-mani*et al.* [24] | High-dimensional biomedical gene-expression | RLWMD | × | × | × | × | × | ✓ | × |
| Ahn, S.*et al.* [25] | Biomedical EEG | GA-based FS | GA | × | × | ✓ | × | ✓ | × |
| Priyanka, R.*et al.* [26] | Biomedical classification | Multiple FS | GA + GWO + BA + PSO | ✓ | × | × | × | ✓ | × |
| Chen *et al.* [27] | Diabetes prediction | Multiple FS | Hybrid | ✓ | Partial | × | × | ✓ | Partial |
| **Pro-posed frame-work** | **High-dimensional gene-expression / RNA-Seq** | **RLWMD + GA + PSO + GWO** | **Multi-strategy** | ✓ | ✓ | **Trans-former Autoen-coder** | **Ensemble Spectral Clustering** | **XGBoost + RF + Trans-former** | **SHAP + LIME** |

✓ = included; × = not included. FS = Feature Selection; RLWMD = Run Length Weighted Mean Difference; LASSO = Least Absolute Shrinkage and Selection Operator; EEG = Electroencephalography; GA = Genetic Algorithm; PSO = Particle Swarm Optimization; GWO = Grey Wolf Optimizer; BA = Bat Algorithm; RF = Random Forest; XGBoost = eXtreme Gradient Boosting; SHAP = SHapley Additive exPlanations; LIME = Local Interpretable Model-agnostic Explanations.

## 3 Proposed Methodology

The proposed framework is an integrated machine-learning pipeline for the analysis of high-dimensional gene-expression data. The framework consists of data preprocessing, hybrid feature selection, consensus feature voting, SHAP-based feature ranking, Transformer-based deep feature learning, ensemble spectral clustering, ensemble classification, and explainable artificial intelligence. Fig. 1 shows the overall architecture of the proposed framework. The methodology aims at reducing the dimensionality and redundancy of gene-expression data while preserving biologically relevant features and allowing for reliable and interpretable predictions.

**Fig 1.**
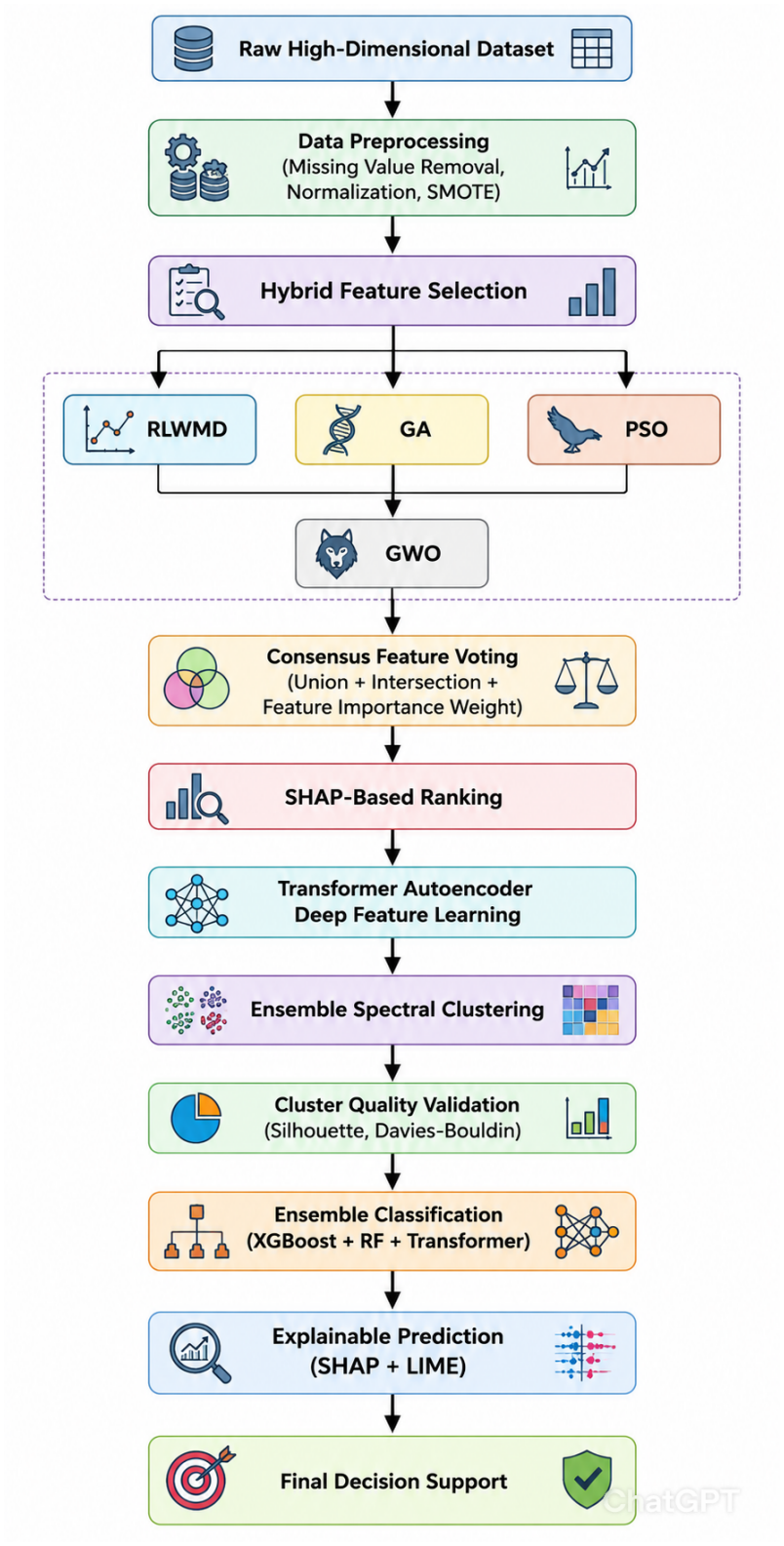
Overall Workflow of the Proposed Methodology.

### 3.1 Raw High-Dimensional Gene-Expression Datasets

In this work, the Gene Expression Cancer RNA-Seq datasets from the UCI Machine Learning Repository is used. The dataset is from the RNA-Seq (HiSeq) Pan-Cancer collection and consists of gene-expression profiles of five common cancer types: breast invasive carcinoma (BRCA), colon adenocarcinoma (COAD), kidney renal clear cell carcinoma (KIRC), lung adenocarcinoma (LUAD), and prostate adenocarcinoma (PRAD). The datasets contains 801 samples and 20,531 gene-expression features, with the samples arranged row-wise and genes as continuous attributes as provided by the UCI repository [29]. The data set includes five tissue/cancer classes that are unevenly distributed. We have 300 samples from BRCA, 78 samples from COAD, 146 samples from KIRC, 141 samples from LUAD, and 136 samples from PRAD, for a total of 801 samples. This distribution is also reported independently in the literature using the same UCI datasets. Fig. 3. shows the class distribution used in this study. The UCI repository explicitly states that there are no missing values in the original dataset. Thus, the raw expression matrix includes full observations for all 801 samples and 20,531 gene features. In this study, we used the Gene Expression Cancer RNA-Seq dataset from the UCI Machine Learning Repository. The dataset has 801 samples and 20,531 gene-expression features for five cancer types: BRCA, COAD, KIRC, LUAD, and PRAD. Expression data were generated using the Illumina HiSeq RNA-Seq platform. No missing values exist in the dataset. The dataset is high-dimensional (*p >> n*), so feature selection is important to remove redundancy and enhance the performance of the subsequent classification. The main characteristics of the dataset are summarized in Table 2.

**Fig 2.**
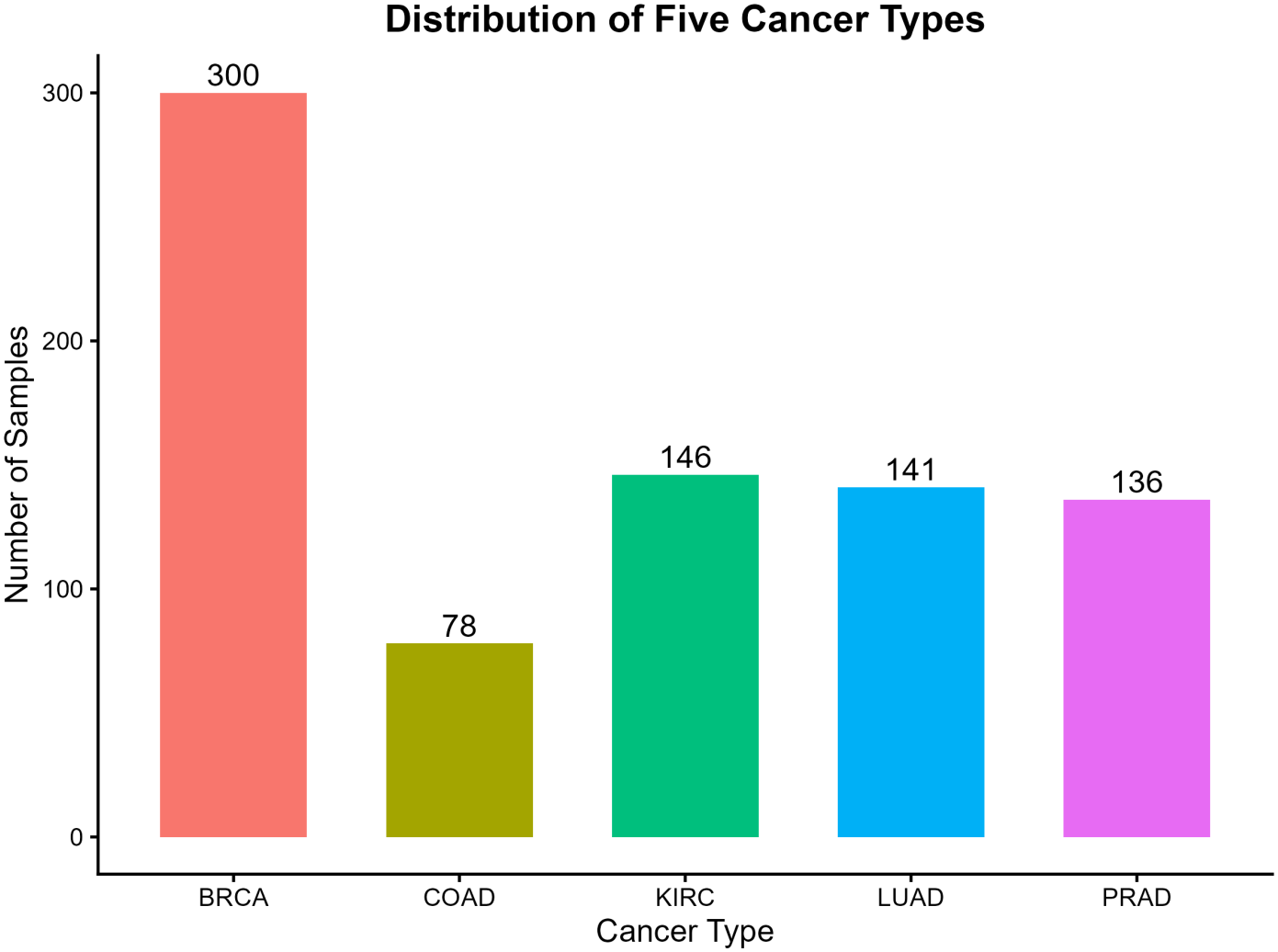
Distribution of samples across the five cancer types in the raw gene-expression datasets.

**Fig 3.**
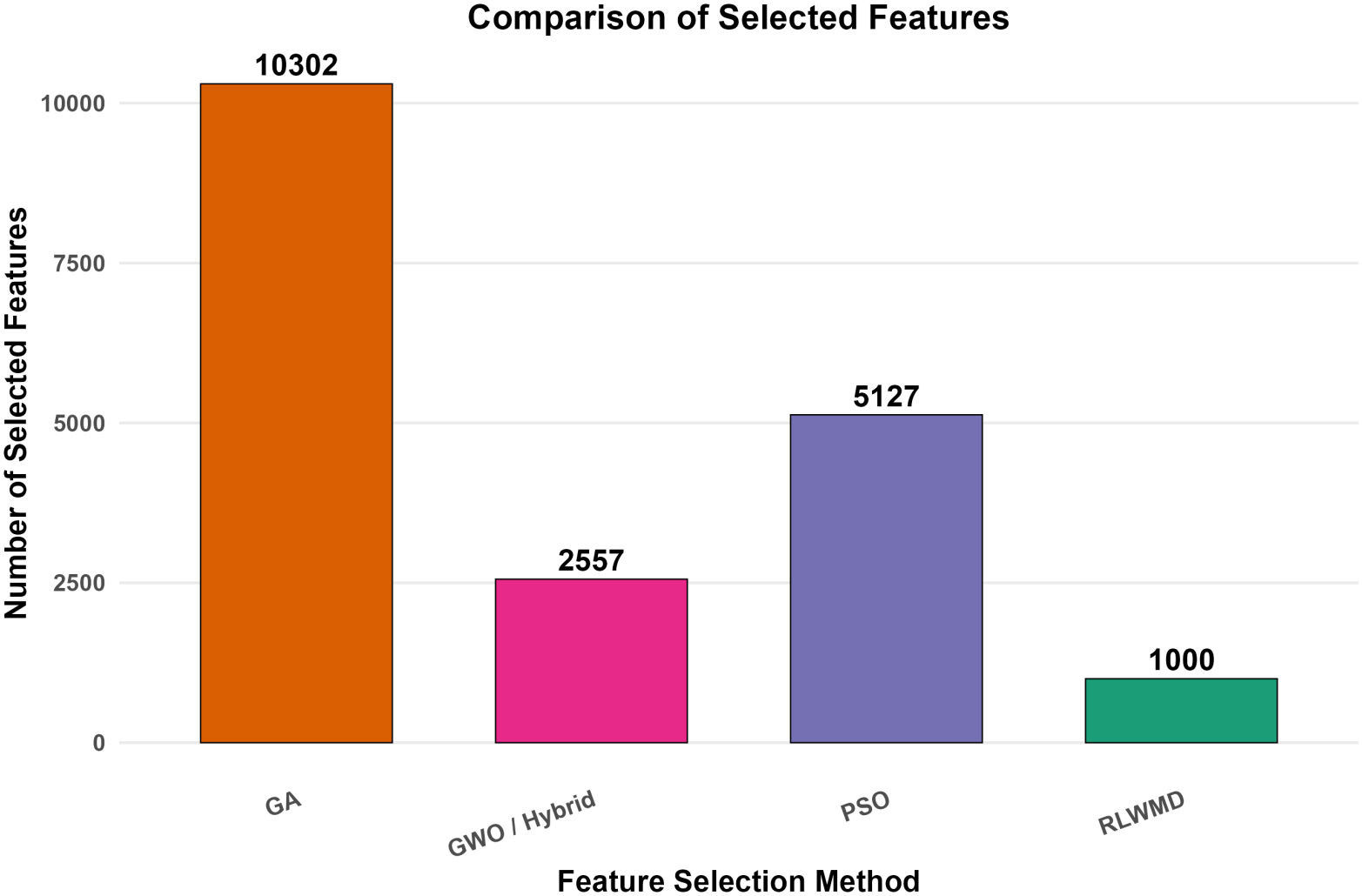
Presents the number of features selected by the individual feature-selection methods.

**Table 2.** Description of the Gene Expression Cancer RNA-Seq dataset.

| **Characteristic** | **Description** | **Proportion (%)** |
|---|---|---|
| **General information** |  |  |
| Dataset | Gene Expression Cancer RNA-Seq | – |
| Source | UCI Machine Learning Repository | – |
| Samples (*n*) | 801 | 100.00 |
| Genes/features (*p*) | 20,531 | – |
| Cancer classes | 5 | – |
| **Class distribution** |  |  |
| BRCA | 300 | 37.45 |
| COAD | 78 | 9.74 |
| KIRC | 146 | 18.23 |
| LUAD | 141 | 17.60 |
| PRAD | 136 | 16.98 |
| **Data characteristics** |  |  |
| Missing values | None | – |
| Feature type | Continuous | – |
| Dimensionality | High-dimensional (*p* ≫ *n*) | – |
| Feature/sample ratio | 25.63:1 | – |
| Imbalance ratio (max/min) | 3.85:1 (BRCA/COAD) | – |

BRCA = Breast invasive carcinoma; COAD = Colon adenocarcinoma; KIRC = Kidney renal clear cell carcinoma; LUAD = Lung adenocarcinoma; PRAD = Prostate adenocarcinoma; UCI = University of California, Irvine; *n* = number of samples; *p* = number of features.

### 3.2 Data Preprocessing

The preprocessing step prepares the raw gene-expression matrix for feature selection and, subsequently, machine learning analysis. The proposed preprocessing pipeline consists of missing-value treatment, low-variance feature removal, normalization, and class-imbalance treatment by SMOTE.

#### 3.2.1 Missing-Value Handling

Missing observations can have a negative impact on downstream statistical analysis, feature-selection procedures, and machine-learning models. Hence, missing values must be correctly identified and treated before developing the model. Previous studies have shown that inappropriate treatment of missing observations can affect model performance and may introduce bias in subsequent analyses [30, 31]. Proper preprocessing is especially important in high-dimensional biomedical datasets, as missing information can impact both feature estimation and downstream predictive performance. Where required, numerical missing observations are imputed using a robust statistical strategy such as median imputation:

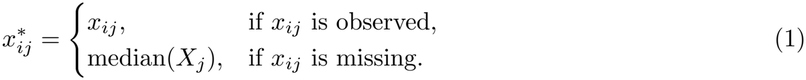

Here, *X*_*j*_ denotes the *j* − *th* gene.

#### 3.2.2 Removal of Zero-Variance Features

Genes with zero or close to zero variance carry little discriminative information as their expression values are almost constant across samples. Such features are removed to reduce the unnecessary dimensionality of datasets [32].

For feature (j), its variance is calculated as

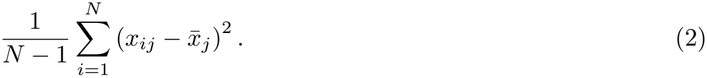

Features satisfying

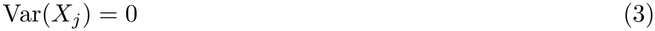

are discarded.

#### 3.2.3 Feature Normalization

The remaining gene-expression features are normalized to decrease the impact of the different numerical scales [33]. As applied, min-max normalization is:

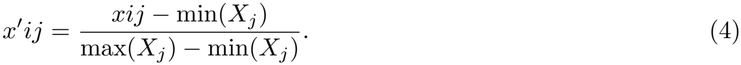

max(*X*_*j*_) − min(*X*_*j*_) Consequently, each feature is transformed to a comparable numerical range.

#### 3.2.4 Class Imbalance Handling

If class distribution is imbalanced, Synthetic Minority Over-sampling Technique (SMOTE) is employed to generate synthetic minority-class observations [34]. For a minority sample *x*_*i*_ and one of its nearest minority neighbours *x*_*nn*_, a synthetic observation can be generated as:

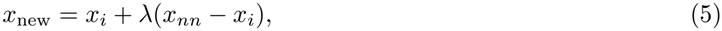

where

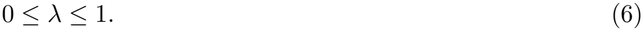

This procedure increases minority-class representation without simply duplicating existing observations.

### 3.3 Hybrid Feature Selection

The proposed framework performs hybrid feature selection using four complementary strategies: RLWMD, Genetic Algorithm (GA), Particle Swarm Optimization (PSO), and Gray Wolf Optimization (GWO). The motivation for using multiple feature-selection strategies is that a certain algorithm may favor features based on its own optimization criterion. Different algorithms can thus detect distinct, potentially informative subsets of genes. The combination of their outputs can serve as a more robust base for feature selection. The hybrid feature-selection stage is shown as:

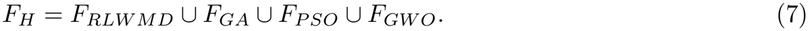

#### 3.3.1 RLWMD-Based Feature Selection

We first adopt RLWMD as a filter-based feature-ranking strategy to effectively handle the extremely high-dimensional feature space. Each gene is given an importance score that reflects its discriminatory power [35]. Let the importance score of feature *f*_*j*_ be:

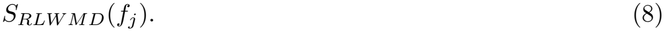

The genes are sorted according to their scores:

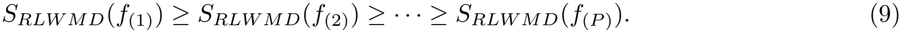

The top-ranked features are retained as candidate features for next stages of optimization. The key goal of RLWMD in this stage is to shrink the search space before using metaheuristic optimization that is more computationally expensive.

#### 3.3.2 Genetic Algorithm-Based Feature Selection

GA is employed to identify an informative subset of candidate genes from the reduced feature space. In the binary representation, each chromosome encodes a possible feature subset, where each gene is represented by a binary decision variable [36, 37]. Thus, a chromosome can be represented as

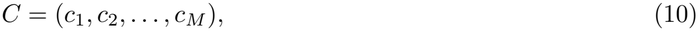

where

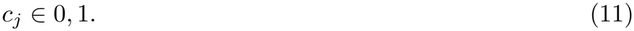

Here *c*_*j*_ = 1 indicates that the corresponding feature is selected, whereas *c*_*j*_ = 0 indicates that the feature is excluded.

The GA iteratively evolves the population through the following operations:

- population initialization,
- fitness evaluation,
- selection,
- crossover,
- mutation, and
- replacement.

These evolutionary operations allow the algorithm to explore different combinations of features and to find feature subsets that offer a good trade-off between predictive performance and feature dimensionality. A general fitness function can be expressed as

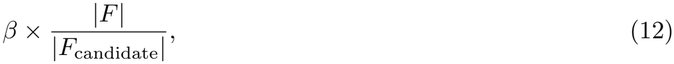

where *Performance* represents the predictive quality obtained using the selected features, |*F*| denotes the number of selected features, |*F*_candidate_| represents the total number of candidate features, and *α* and *β* are weighting parameters. The second term penalizes unnecessarily large feature subsets, thereby encouraging the selection of compact and informative gene sets.

#### 3.3.3 Particle Swarm Optimization-Based Feature Selection

PSO is employed as a second population-based optimization strategy for identifying an informative subset of candidate genes. Each particle can be viewed as a possible feature subset, and the particles update their position iteratively according to their own best solution and the best solution obtained by the whole population [38, 39]. The velocity of particle *i* at iteration *t* + 1 is updated as:

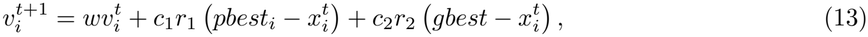

where *w* is the inertia coefficient, *c*_1_ and *c*_2_ are acceleration coefficients, *r*_1_ and *r*_2_ are random values in the range [0, 1], *pbest*_*i*_ represents the personal best solution of particle *i*, and *gbest* represents the global best solution identified by the swarm [39].

The particle position is subsequently updated as:

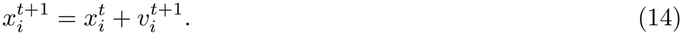

Through these iterative updates, the particles explore the candidate feature space and converge toward promising feature subsets. The resulting feature subset selected by PSO is denoted by:

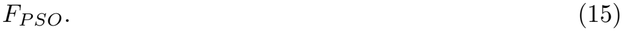

#### 3.3.4 GWO-Based Feature Optimization

GWO is employed to further optimize the candidate feature space. The algorithm is inspired by the social hierarchy and cooperative hunting behavior of grey wolves. In the GWO framework, the best candidate solutions are represented by the leading wolves, namely *α, β*, and *δ*, while the remaining candidate solutions constitute the *ω* group [40].

The best solutions are represented as:

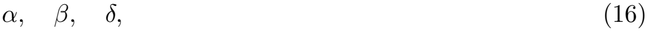

while the remaining solutions represent the *ω* group.

The position of a candidate solution is updated according to the positions of the leading wolves. In the proposed framework, GWO operates on the candidate feature set obtained from the preceding selection strategies and searches for an optimized feature subset. This hierarchical search mechanism enables the algorithm to balance exploration of the candidate space with exploitation of promising solutions.

The resulting optimized feature subset is denoted by:

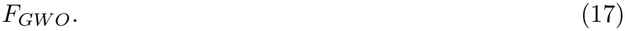

The use of GWO complements GA and PSO by providing a different population-based search mechanism for identifying informative combinations of genes.

### 3.4 Consensus Feature Voting

The outputs of RLWMD, GA, PSO, and GWO are integrated using the proposed *Consensus Feature Voting* mechanism. Combining multiple feature selection strategies can improve the robustness and stability of the selected feature set by reducing dependence on any single selection method [41, 42].

Let the feature subsets obtained from the four strategies be:

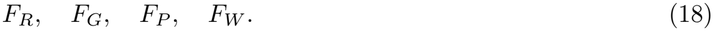

The union of all selected features is defined as:

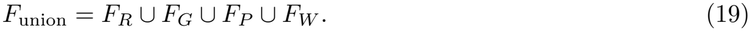

The intersection of the four feature subsets is defined as:

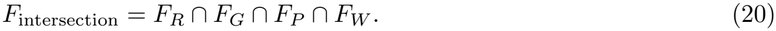

The union provides a broad candidate set, whereas the intersection identifies features consistently selected by all four strategies. Such aggregation of multiple feature-selection outputs is useful for improving the robustness of feature selection in high-dimensional biological data.

To further differentiate the selected features, a selection-frequency weight is calculated as:

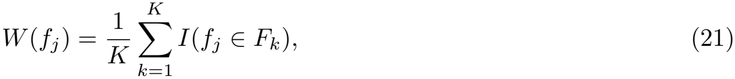

where *K* = 4 represents the number of feature-selection strategies and *I*(·) is an indicator function.

Thus,

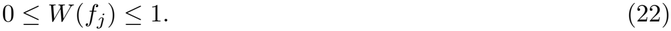

A feature selected by all four strategies obtains the maximum consensus weight of 1, whereas a feature selected by only one strategy receives a lower weight.

The final consensus feature set is therefore obtained by combining the union, intersection, and weighted feature sets:

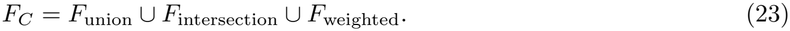

This mechanism reduces the dependency on any single feature-selection algorithm and improves the stability of the selected feature set.

### 3.5 SHAP-Based Feature Ranking

Following consensus selection, SHAP (SHapley Additive exPlanations) is employed to quantify the contribution of individual features to model predictions. SHAP provides an additive feature-attribution framework in which each feature is assigned an importance value for a particular prediction [43, 44].

For a prediction model *f* (*x*), the prediction can be represented as:

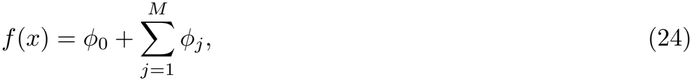

where *ϕ*_*j*_ represents the SHAP contribution of feature *j*, and *ϕ*_0_ represents the expected model output [43].

The global importance of feature *j* is calculated using its mean absolute SHAP value:

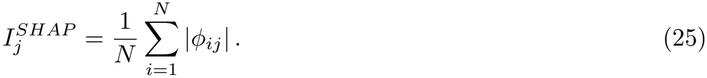

Mean absolute SHAP values provide a global measure of feature importance by quantifying the average magnitude of each feature’s contribution across the observations [44].

Features are then ranked according to their global SHAP importance:

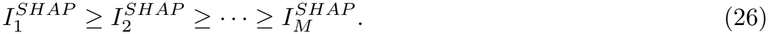

This step provides an interpretable ranking of the consensus-selected genes and identifies the most influential features for downstream learning.

### 3.6 Transformer Autoencoder for Deep Feature Learning

The SHAP-ranked features are subsequently supplied to a Transformer Autoencoder to learn compact nonlinear representations. Transformer-based autoencoder architectures can learn latent representations through encoder–decoder reconstruction, while self-attention mechanisms enable the modelling of contextual relationships among input features [45, 46].

Let the selected feature vector be:

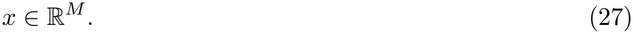

The Transformer encoder maps the input into a latent representation:

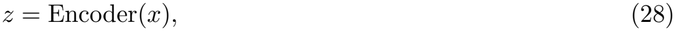

where

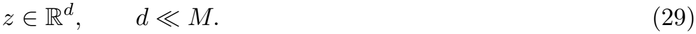

The decoder reconstructs the original input:

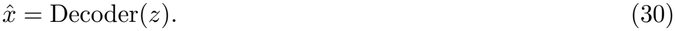

The reconstruction objective is defined using the mean squared reconstruction error:

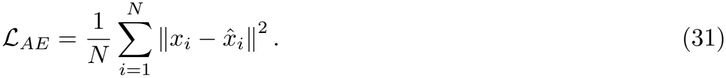

The Transformer architecture enables the model to learn relationships among features through attention mechanisms. In contrast to conventional dimensionality-reduction methods, the learned representation can capture nonlinear dependencies among the selected genes [46].

The resulting latent representation *Z* is subsequently used for clustering and classification.

### 3.7 Consensus Feature Selection

The learned latent representation is used for unsupervised structural analysis through Ensemble Spectral Clustering. Spectral clustering represents the data as a similarity graph and exploits the eigenstructure of the corresponding graph Laplacian to identify cluster structure [47]. Ensemble clustering can further improve the robustness of clustering by combining multiple clustering configurations, which is particularly useful for high-dimensional gene-expression data [48]. Given the latent representation

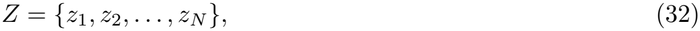

a similarity matrix *A* is constructed as

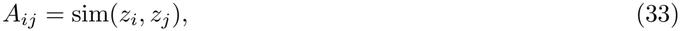

where sim( ·, ·) denotes a similarity function between two latent representations. The corresponding degree matrix is defined as

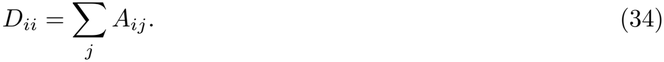

The normalized graph Laplacian can then be expressed as

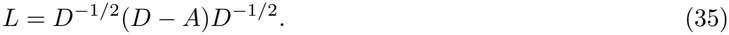

The eigenvectors corresponding to the smallest relevant eigenvalues are used to construct a lower-dimensional spectral representation, after which clustering is performed.

To improve clustering robustness, multiple spectral clustering configurations can be combined to obtain an ensemble clustering solution. This aggregation strategy is particularly relevant to high-dimensional gene-expression data, where ensemble approaches can help identify stable and biologically meaningful patterns. The final cluster assignment is represented as

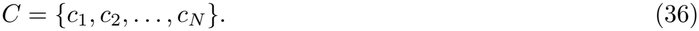

This stage allows the framework to identify latent biological or phenotypic structures that may not be directly observable from the original high-dimensional feature space.

### 3.8 Ensemble Spectral Clustering

The spectral clustering ensemble builds a similarity graph from the latent representation Z and clusters the eigenvectors of its normalized Laplacian graph [47], with multiple configurations aggregated into a final assignment. The learned latent representation is used for unsupervised structural analysis through Ensemble Spectral Clustering. Spectral clustering represents the data as a similarity graph and exploits the restructuring of the corresponding graph Laplacian to identify cluster structure. Ensemble clustering can further improve the robustness of clustering by combining multiple clustering configurations, which is particularly useful for high-dimensional gene-expression data [48].

Given the latent representation

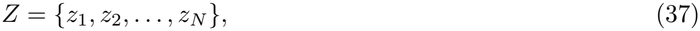

a similarity matrix *A* is constructed as

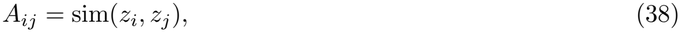

where sim(·,·) denotes a similarity function between two latent representations. The corresponding degree matrix is defined as

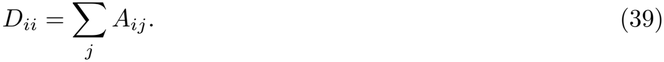

The normalized graph Laplacian can then be expressed as

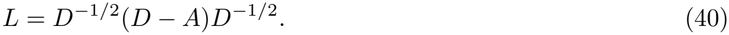

The eigenvectors corresponding to the smallest relevant eigenvalues are used to construct a lower-dimensional spectral representation, after which clustering is performed.

To improve clustering robustness, multiple spectral clustering configurations can be combined to obtain an ensemble clustering solution. This aggregation strategy is particularly relevant to high-dimensional gene-expression data, where ensemble approaches can help identify stable and biologically meaningful patterns. The final cluster assignment is represented as

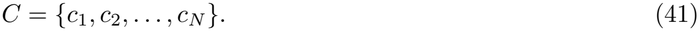

This stage allows the framework to identify latent biological or phenotype structures that may not be directly observable from the original high-dimensional feature space.

### 3.9 Cluster Quality Validation

The quality of the generated clusters is evaluated using Silhouette Score and Davies-Bouldin Index (DBI).

#### 3.9.1 Silhouette Score

For sample *i*, the Silhouette coefficient evaluates the compactness of its own cluster relative to its separation from the nearest neighboring cluster [49, 50].

It is defined as

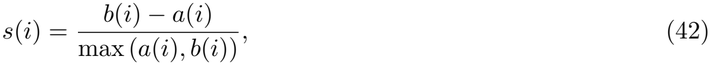

where *a*(*i*) represents the average intra-cluster distance for sample *i*, and *b*(*i*) represents the minimum average distance from sample *i* to another cluster.

The overall Silhouette Score is calculated as

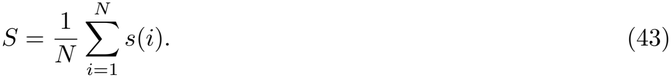

A higher Silhouette Score indicates better cluster separation and cohesion

#### 3.9.2 Davies-Bouldin Index

The Davies–Bouldin Index (DBI) evaluates clustering quality by comparing within-cluster dispersion with the separation between cluster centroids [51].

It is defined as

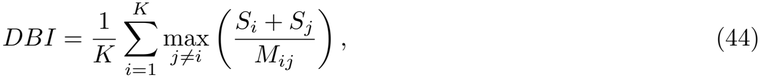

where *S*_*i*_ and *S*_*j*_ represent the intra-cluster scatter measures for clusters *i* and *j*, respectively, and *M*_*ij*_ represents the distance between their cluster centroids. A lower DBI indicates better clustering quality because it corresponds to lower within-cluster dispersion and greater separation between clusters.

### 3.10 Ensemble Classification

After clustering and learning the latent representations, the framework employs three complementary models for supervised classification: XGBoost, Random Forest, and a Transformer classifier. The framework exploits the heterogeneous learners to take advantage of different learning mechanisms and integrate their prediction information by an ensemble strategy. Ensemble methods can improve robustness by combining the outputs of multiple complementary learners instead of a single classifier [52].

#### 3.10.1 XGBoost Classifier

XGBoost is employed as a gradient-boosting classifier to capture nonlinear relationships among the learned latent features. The method constructs an ensemble of decision trees sequentially, with subsequent trees focusing on correcting the errors of previously constructed trees [53]. XGBoost has remained an effective approach for structured and tabular classification problems including biomedical data analysis. For an input sample *x*, the XGBoost classifier produces a class-specific prediction probability denoted by:

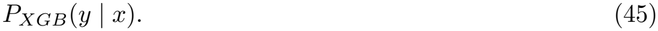

The resulting probability vector is subsequently supplied to the ensemble aggregation stage.

#### 3.10.2 Random Forest Classifier

Random Forest is employed as a bagging-based classifier to provide a complementary tree-ensemble learning mechanism. It constructs multiple decision trees using randomized samples and feature subsets and combines their predictions to obtain the final output [54]. Random Forest has also been applied to gene-expression classification and cancer-type prediction, demonstrating its suitability for high-dimensional biological datasets. For an input sample *x*, Random Forest classifier produces the prediction probability:

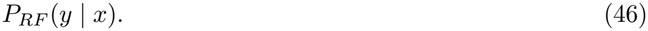

The probability distribution obtained from Random Forest is then incorporated into the weighted ensemble.

#### 3.10.3 Transformer Classifier

The Transformer classifier is employed to exploit nonlinear dependencies within the learned latent representation. Transformer architectures use self-attention to model relationships among input representations and have increasingly been applied to structured and biological data [55, 56]. Recent work has also demonstrated the application of Transformer-based representation learning directly to gene-expression data, particularly for modelling high-dimensional and context-dependent gene-expression patterns [57]. For an input sample *x*, the Transformer classifier generates the prediction probability:

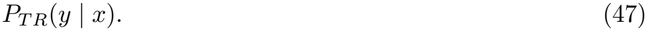

The Transformer prediction provides a complementary nonlinear representation-learning perspective to the tree-based XGBoost and Random Forest classifiers.

#### 3.10.4 Weighted Ensemble Classification

For each input sample *x*, the three classifiers produce the class-specific probabilities

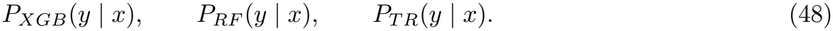

The final ensemble probability is obtained using weighted probability aggregation. This approach allows the contribution of each classifier to be adjusted according to its predictive importance [58].

The ensemble probability for class *y* is defined as

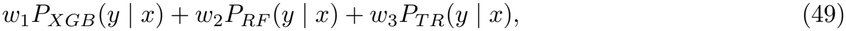

subject to

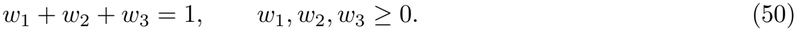

Here *w*_1_, *w*_2_, and *w*_3_ are weights assigned to XGBoost, Random Forest, and Transformer classifier, respectively.

The final predicted class is determined by selecting the class with the highest ensemble probability:

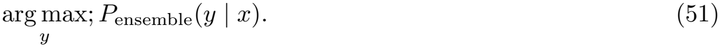

This weighted ensemble strategy combines the complementary learning characteristics of gradient boosting, bagging, and Transformer-based nonlinear representation learning. By aggregating heterogeneous classifiers, the framework reduces reliance on the predictive behavior of any single model and provides a more robust final classification decision.

### 3.11 Classification Performance Evaluation

The classification models are evaluated using accuracy, precision, recall, F1-score, ROC-AUC, and the Matthews Correlation Coefficient (MCC), which together give a more reliable assessment than accuracy alone under class imbalance [59, 60].

The classification models are evaluated using multiple performance measures rather than relying only on accuracy. This provides a more comprehensive assessment of predictive performance, particularly when the class distribution is imbalanced. The principal evaluation metrics include:

#### Accuracy

Accuracy measures the proportion of correctly classified samples among all samples and is defined as

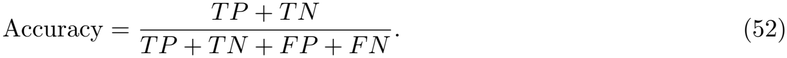

#### Precision

Precision measures the proportion of correctly predicted positive samples among all samples predicted as positive:

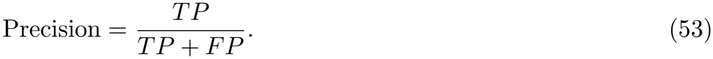

#### Recall

Recall, also referred to as sensitivity, measures the proportion of actual positive samples that are correctly identified:

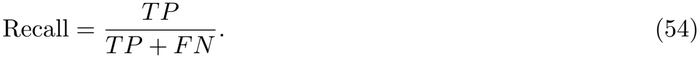

#### F1-Score

The F1-score provides a harmonic mean of precision and recall and is useful when both measures need to be considered simultaneously:

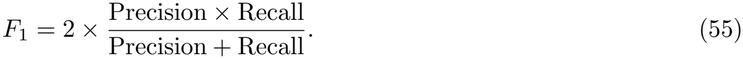

In addition, Receiver Operating Characteristic–Area Under the Curve (ROC–AUC) and Matthews Correlation Coefficient (MCC) are considered to provide a more comprehensive evaluation of classifier performance, particularly when class distributions are unequal. ROC–AUC evaluates the discriminative ability of a classifier across different decision thresholds, whereas MCC summarizes the relationship between the predicted and actual classes. Recent studies have highlighted the importance of using multiple complementary metrics rather than relying on accuracy alone when evaluating classification models under class imbalance.

### 3.12 Explainable Prediction Using SHAP and LIME

The final stage of the proposed framework focuses on model interpretability. Although the ensemble model provides predictive results, understanding why a particular prediction is generated is important for biomedical applications. Therefore, two complementary explanation techniques are employed: SHAP for global and local feature attribution and LIME for local approximation and instance-level explanation [61, 62].

- **SHAP**: for global and local feature attribution.
- **LIME**: for local approximation & instance-level explanation.

SHAP identifies the contribution of individual genes to model output. Positive SHAP values indicate that a feature contributes toward a particular prediction, whereas negative values indicate a contribution in the opposite direction. LIME approximates complex prediction model locally around an individual sample using an interpretable surrogate model. For a sample *x*_*i*_, LIME generates perturbed samples around the neighbourhood of *x*_*i*_ and fits a locally interpretable model to approximate the behaviour of the original classifier.

### 3.13 Algorithm

#### Algorithm 1

Consensus-weighted hybrid feature selection

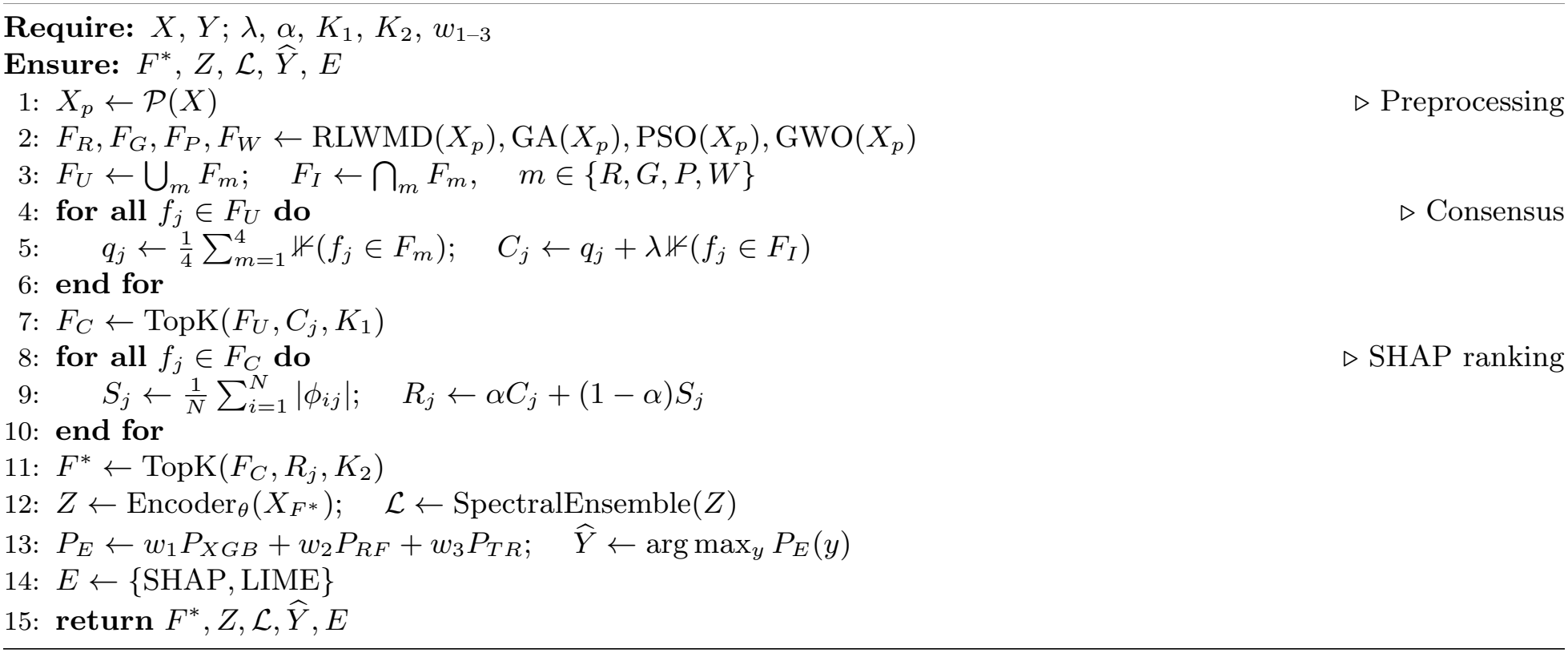

## 4 Results and Discussion

### 4.1 Experimental Results

The proposed framework was evaluated on the high-dimensional gene-expression dataset to assess its effectiveness in feature reduction, feature stability, representation learning, clustering, and classification. The experimental analysis was performed progressively, allowing each major component to be evaluated independently as well as within the complete framework. The original datasets contains 801 samples and 20,531 gene-expression features, resulting in a feature-to-sample ratio of approximately 25.63:1. The proposed framework therefore performs progressive dimensional reduction before applying computationally intensive learning algorithms.

### 4.2 Comparative Feature-Selection Performance

The original dataset has 20,531 gene features, which is a high-dimensional feature space for only 801 observations. Direct application of computationally intensive optimization and classification algorithms on this feature space increases computational complexity and possibly leads to the introduction of irrelevant or redundant information. In Figure 3, RLWMD reduced the feature space to 1,000 genes (95.13%), GA and PSO retained 10,302 and 5,127 genes, respectively. The results indicate that RLWMD gives a more aggressive initial dimensionality reduction, while optimization-based methods find a wider candidate feature space. Detailed reduction results are presented in Table 3. The results suggest that the proposed framework reduces dimensionality in a stepwise fashion, instead of using a single feature-selection criterion. GA and PSO search the feature space from different optimization perspectives, while RLWMD acts as a preliminary filtering procedure. Three feature-selection techniques were used separately to solve this problem: RLWMD, Genetic Algorithm (GA), and Particle Swarm Optimization (PSO). The suggested consensus process was then used to merge their chosen feature sets. The RLWMD method reduces the initial 20,531 features to 1,000 features with a 95.13% reduction. PSO selected 5,127 features with a 75.03% reduction, while GA selected 10,302 features with a relatively small reduction of 49.82%.

**Table 3.** Dataset and dimensionality-reduction characteristics.

| **Parameter** | **Value** |
|---|---|
| Number of samples | 801 |
| Initial number of genes | 20,531 |
| Number of classes | 5 |
| Feature-to-sample ratio | 25.63:1 |
| Features after RLWMD | 1,000 |
| Features after GA | 10,302 |
| Features after PSO | 5,127 |
| Features after GWO | 2,557 |
| Consensus-selected features | 641 |
| SHAP-selected features | 20 |
| Final feature representation | 20 |

The feature-to-sample ratio is the number of initial genes divided by the number of samples.

### 4.3 Consensus Feature Voting

To determine the reliability and consistency of the selected genes, a consensus feature voting strategy was applied to the combined feature sets. Each feature was assigned a voting level according to the number of feature-selection methods that selected it. A feature selected by all three methods received a 3/3 vote, whereas features selected by two or one method received 2/3 and 1/3 votes, respectively. The consensus ranking of the selected features is presented in Figure 4. The merged feature sets were subjected to a consensus feature voting approach to assess the dependability of the chosen genes. A voting score is assigned to each feature based on how many feature-selection strategies choose it. Table 4 displays the distribution of votes. The distribution of features according to the number of supporting feature-selection methods is visually illustrated in Figure 5. Among the 13,232 consensus features, only 140 features (1.06%) were independently selected by all three methods. A further 2,917 features (22.05%) were selected by two of the three methods, while 10,175 features (76.90%) were selected by only one method.

**Fig 4.**
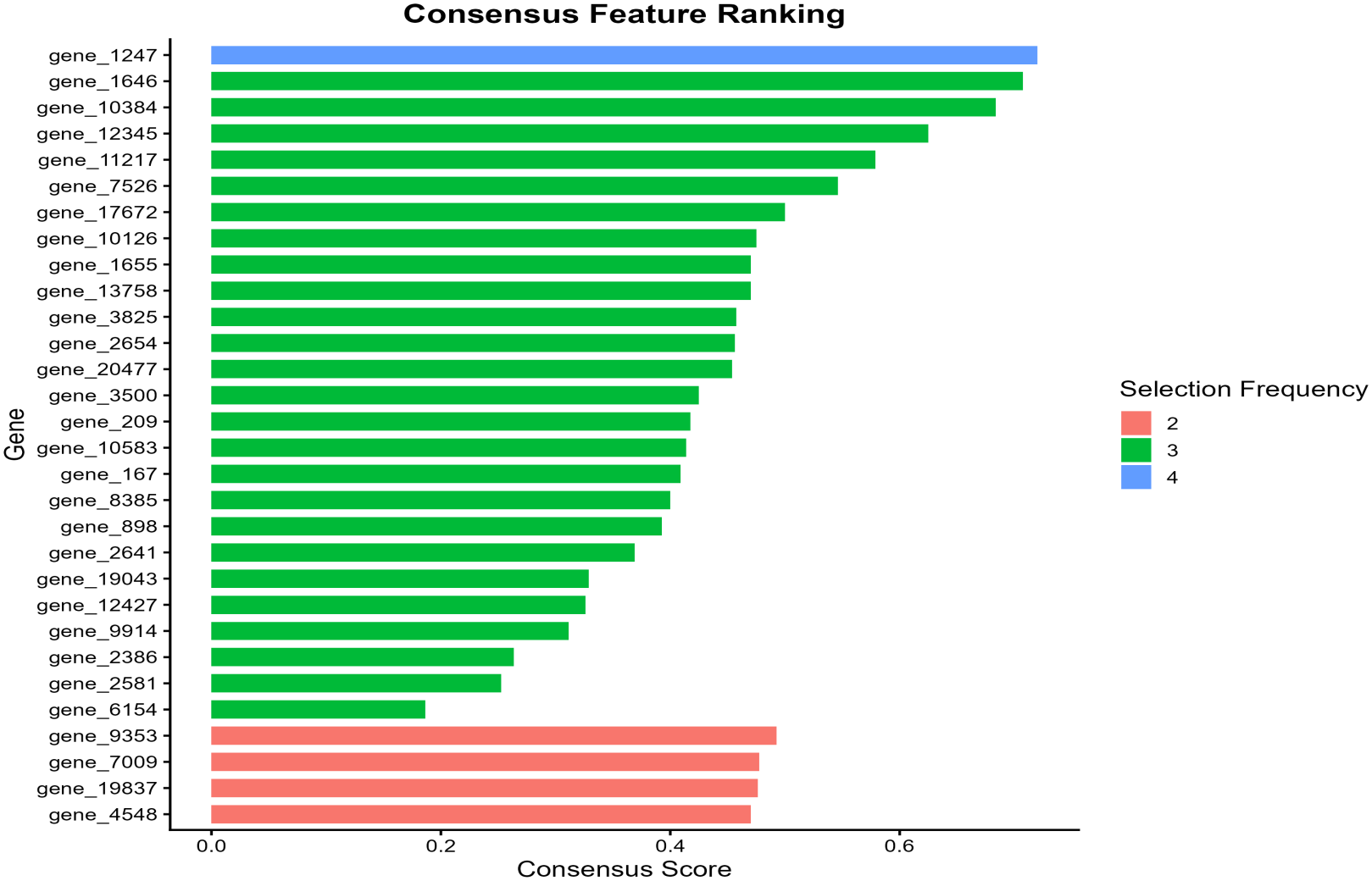
Consensus feature ranking based on the selection frequency across the three feature-selection methods.

**Fig 5.**
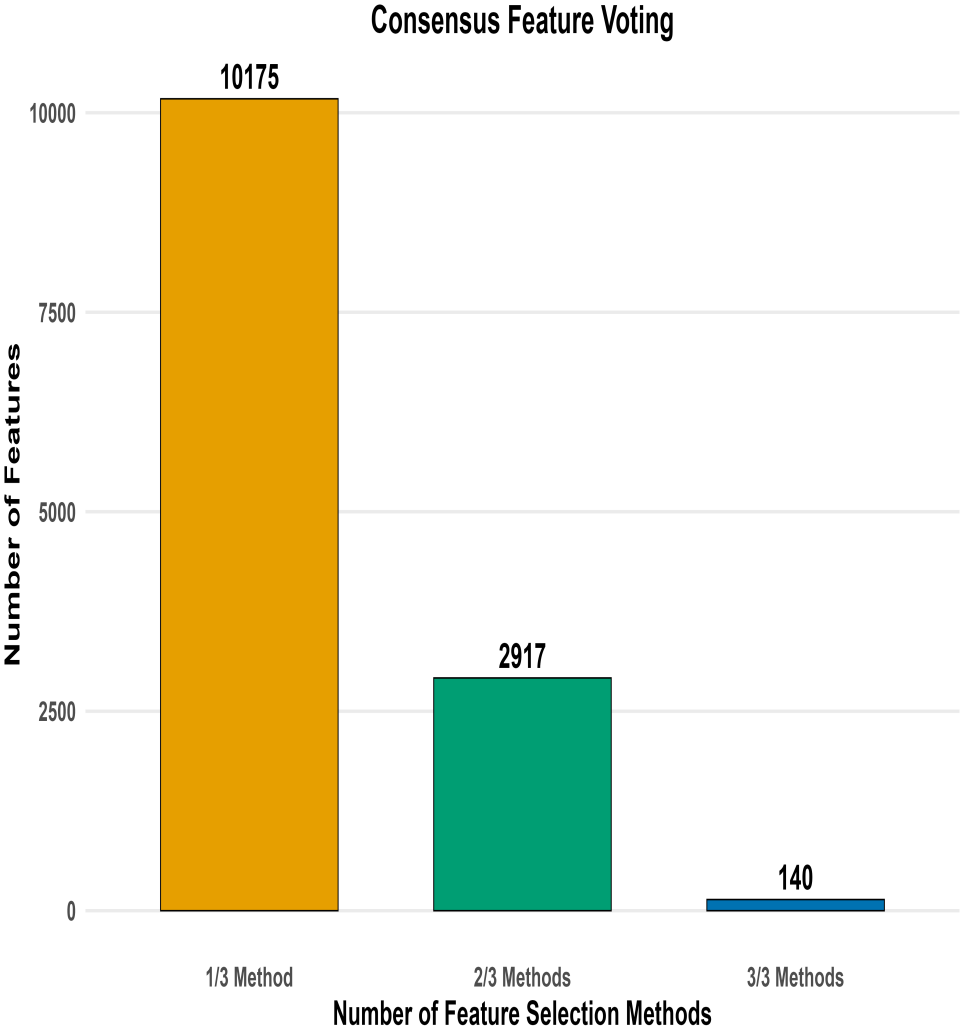
Distribution of consensus features according to the number of feature-selection methods supporting each feature.

**Table 4.** Dimensional reduction across feature-selection stages.

| **Stage** | **Number of features** | **Reduction (%)** |
|---|---|---|
| Original dataset | 20,531 | 0.00 |
| RLWMD | 1,000 | 95.13 |
| GA | 10,302 | 49.82 |
| PSO | 5,127 | 75.03 |
| Consensus union | 13,232 | 35.55 |
| Top 200 RF features | 200 | 99.03 |

Reduction (%) is calculated relative to the original 20,531 genes.

### 4.4 Overlap Analysis among Feature-Selection Methods

The concordance among RLWMD, GA, PSO, and GWO was then assessed to ensure the consistency of the selected gene subsets. Pairwise overlap counts are shown in Supplementary Table 6 and Figure 6 The largest common subset is between GA and PSO (2,557 genes), while the overlap between RLWMD and the optimization-based methods is smaller (511 genes with GA and 269 genes with PSO). This demonstrates that RLWMD and optimization-based methods extract partly complementary information, supporting the multi-strategy feature selection framework. The final GWO/hybrid feature set contains 2557 genes, which is an 87.55% reduction of the original. The overlap among the selected feature sets was further investigated to determine the degree of agreement between RLWMD, GA, PSO, and GWO. The common-feature analysis is summarized in Table 6.

**Fig 6.**
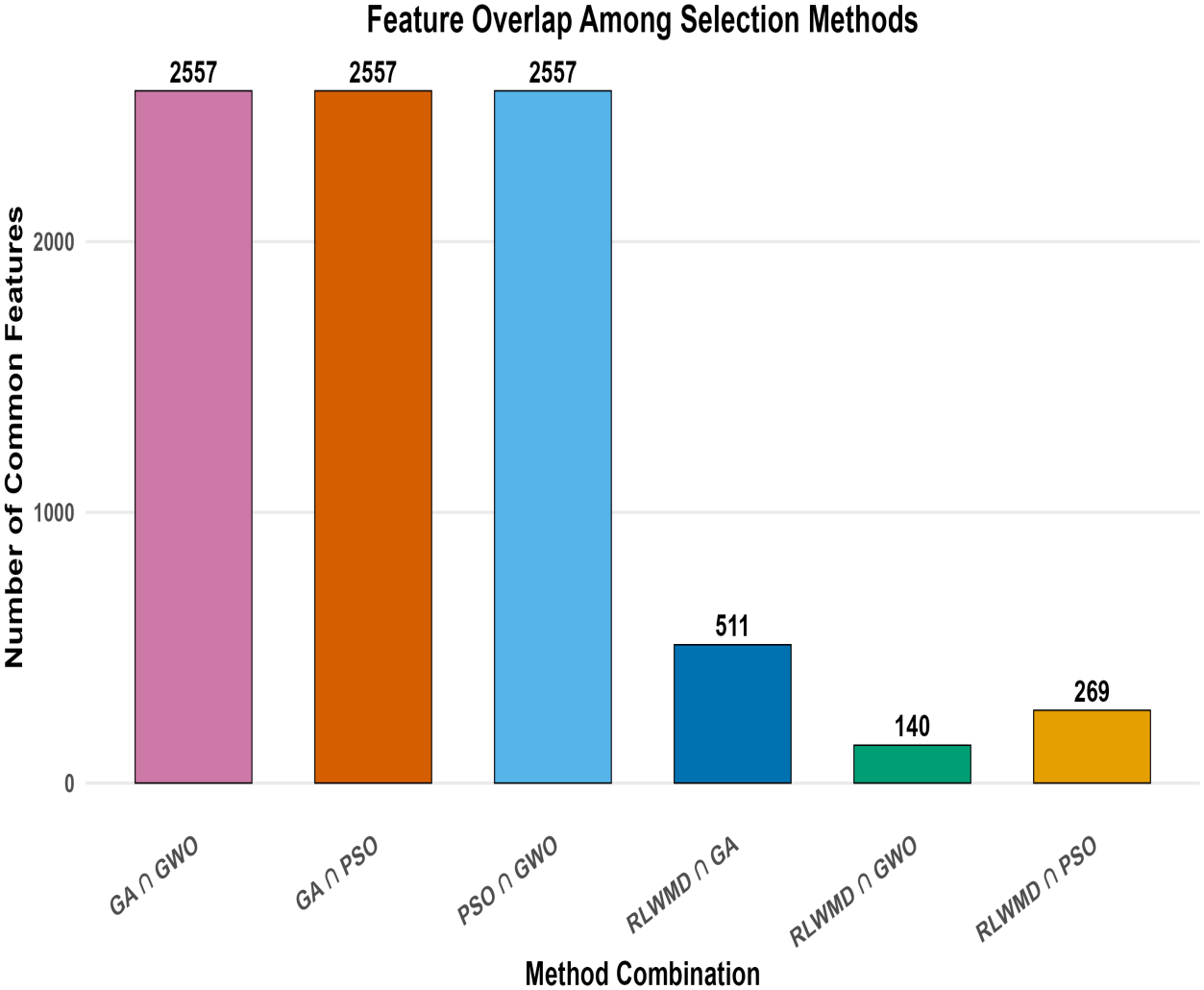
Number of common features shared among different feature-selection method combinations.

**Table 5.** Distribution of features according to consensus voting level.

| **Voting level** | **Number of features** | **Percentage (%)** |
|---|---|---|
| 3/3 methods | 140 | 1.06 |
| 2/3 methods | 2,917 | 22.05 |
| 1/3 method | 10,175 | 76.90 |
| **Total** | **13,232** | **100.00** |

Percentages are calculated relative to the 13,232 features in the consensus union.

**Table 6.** Common features identified between feature-selection methods.

| **Comparison** | **Common features** |
|---|---|
| RLWMD ∩ GA | 511 |
| RLWMD ∩ PSO | 269 |
| RLWMD ∩ GWO | 140 |
| GA ∩ PSO | 2,557 |
| GA ∩ GWO | 2,557 |
| PSO ∩ GWO | 2,557 |

Values are the sizes of the pairwise intersections of the selected feature sets.

The largest intersection is between GA and PSO, with 2,557 features in common. This agreement indicates that despite using different population-based optimization mechanisms, both methods identify a substantial common subset of genes. The proposed GWO/hybrid feature set contains 2,557 features, corresponding to the common GA–PSO feature subset in the reported results. Relative to the original 20,531-dimensional feature space, this represents an 87.55% reduction. The resulting feature space is therefore substantially smaller while retaining features supported by multiple optimization strategies. The overlap between RLWMD and the optimization-based methods is comparatively smaller, with 511 features overlapping between RLWMD and GA and 269 features overlapping between RLWMD and PSO. This difference suggests that RLWMD and the optimization-based methods capture partially complementary characteristics of the gene-expression data. Such complementarity supports the use of a multi-strategy feature-selection framework rather than relying exclusively on a single filtering method.

### 4.5 SHAP-Based Feature Ranking & Feature Refinement

Following the consensus feature voting stage, the selected candidate features were further evaluated using model-based feature importance analysis. SHAP (SHapley Additive exPlanations) was employed to quantify the contribution of individual features to the predictive model. The mean absolute SHAP value was calculated for each feature to determine its overall importance across the dataset. Figure 7 presents the top 20 features ranked according to their mean SHAP importance values.

**Fig 7.**
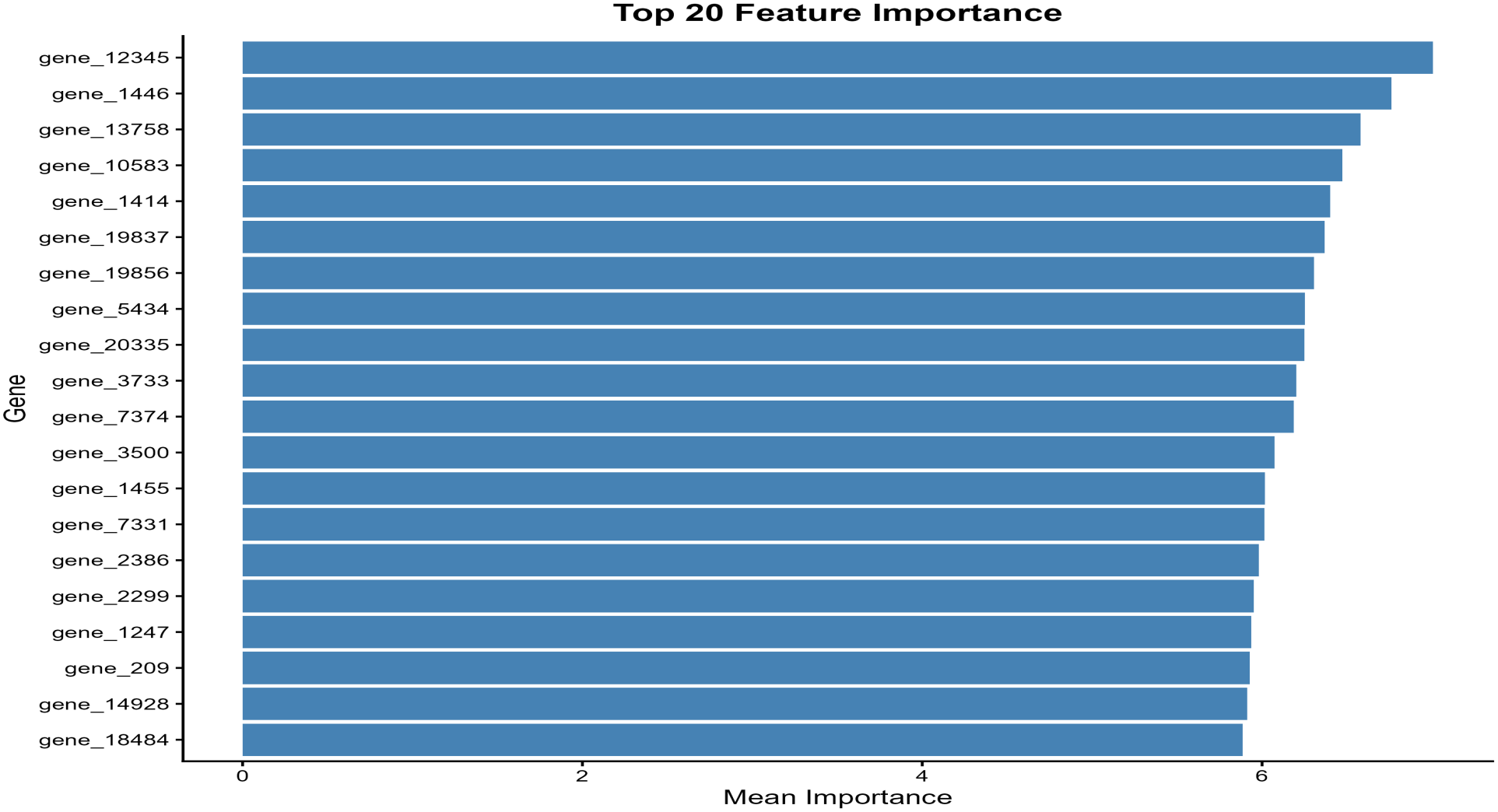
Global SHAP-based feature importance ranking of the top 20 selected features. Higher mean absolute SHAP values indicate greater contributions of individual features to the predictive model.

To provide an additional independent assessment of feature relevance, Random Forest feature importance was also calculated using the Mean Decrease in Gini criterion. This analysis evaluates the contribution of each feature to reducing classification impurity across the decision trees. Figure 8 shows the top 20 features identified by the Random Forest importance analysis. The comparison between SHAP-based and Random Forest-based importance rankings provides complementary evidence regarding the predictive relevance of the selected genes.

**Fig 8.**
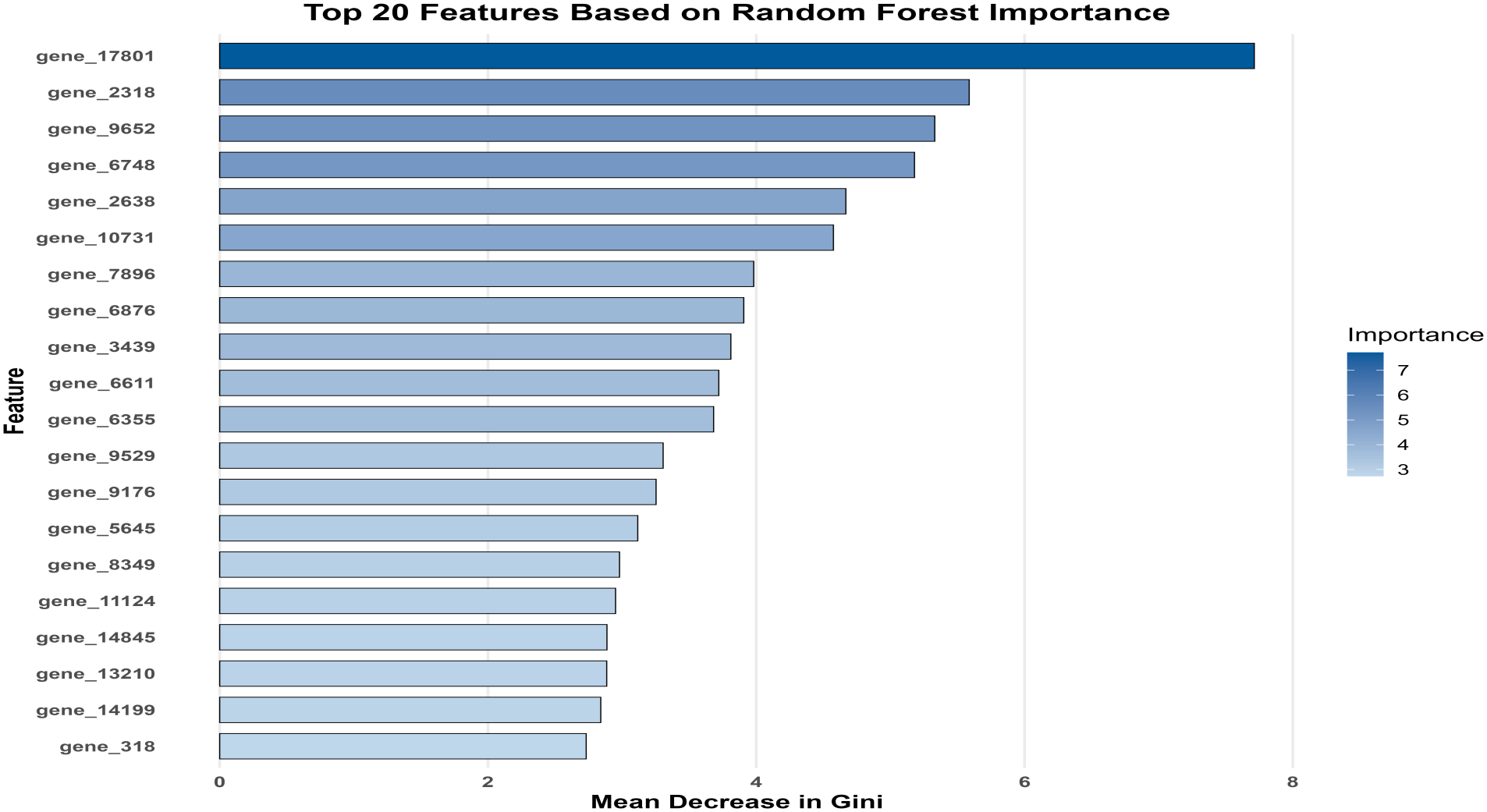
Top 20 features ranked according to Random Forest importance using the Mean Decrease in Gini criterion. Higher values indicate greater contributions to reducing classification impurity.

The combination of consensus voting, SHAP-based ranking, and Random Forest importance analysis provides a multi-level feature evaluation strategy. Consensus voting ensures methodological agreement among the feature-selection techniques, while SHAP and Random Forest analyses evaluate the predictive contribution of the retained features. This integrated approach improves the reliability of the final feature subset used for subsequent deep representation learning.

### 4.6 Autoencoder-Based Deep Feature Learning

The refined feature subset obtained from the SHAP and Random Forest importance analyses was subsequently processed using an autoencoder-based deep feature-learning model. The objective of this stage was to transform the selected high-dimensional feature representation into a compact latent space while preserving the underlying discriminative information. The autoencoder consists of an encoder and decoder network. The encoder learns to compress the input features into a lower-dimensional latent representation, which is then reconstructed back to the original feature space through the decoder.

In Figure 9, original feature representation is compressed from the input dimension into a latent space of reduced dimensionality. The learned latent representation captures important nonlinear relationships among the selected features and serves as the input for subsequent clustering & classification stages.

**Fig 9.**
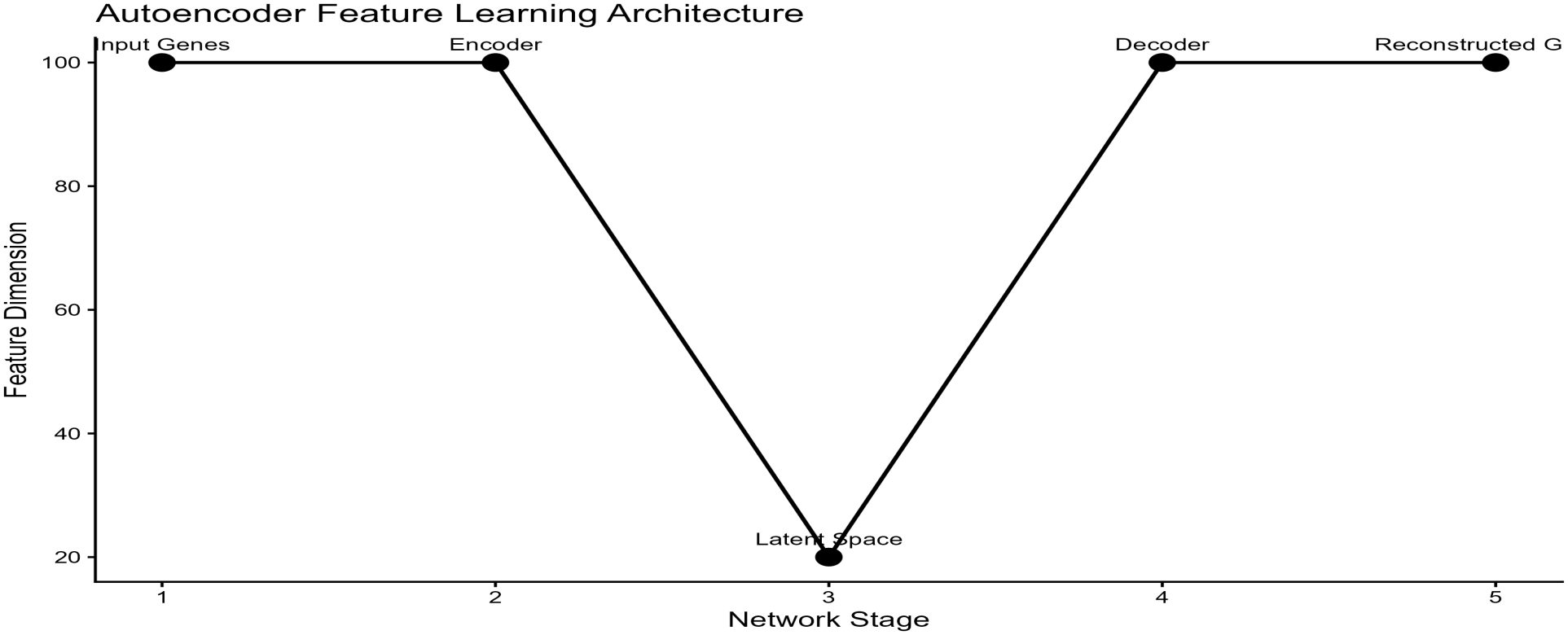
Architecture of autoencoder-based deep feature-learning model. The input feature representation is encoded into a lower-dimensional latent space and subsequently reconstructed through decoder network.

#### Training and Validation Loss Analysis

The training and validation mean squared reconstruction loss of the Transformer Autoencoder was used to monitor the convergence for 30 epochs. Both losses decreased gradually (training loss from 1.01 to 0.96, validation loss from 1.08 to 1.02), and the validation curve followed the training curve closely, indicating stable learning without evident overfitting.

The performance and convergence of the Transformer Autoencoder were evaluated using the mean squared reconstruction loss on both the training and validation datasets. Monitoring both losses provides an indication of the model’s learning behaviour and generalization capability. **Figure 10** illustrates the training and validation reconstruction losses over 30 epochs.

**Fig 10.**
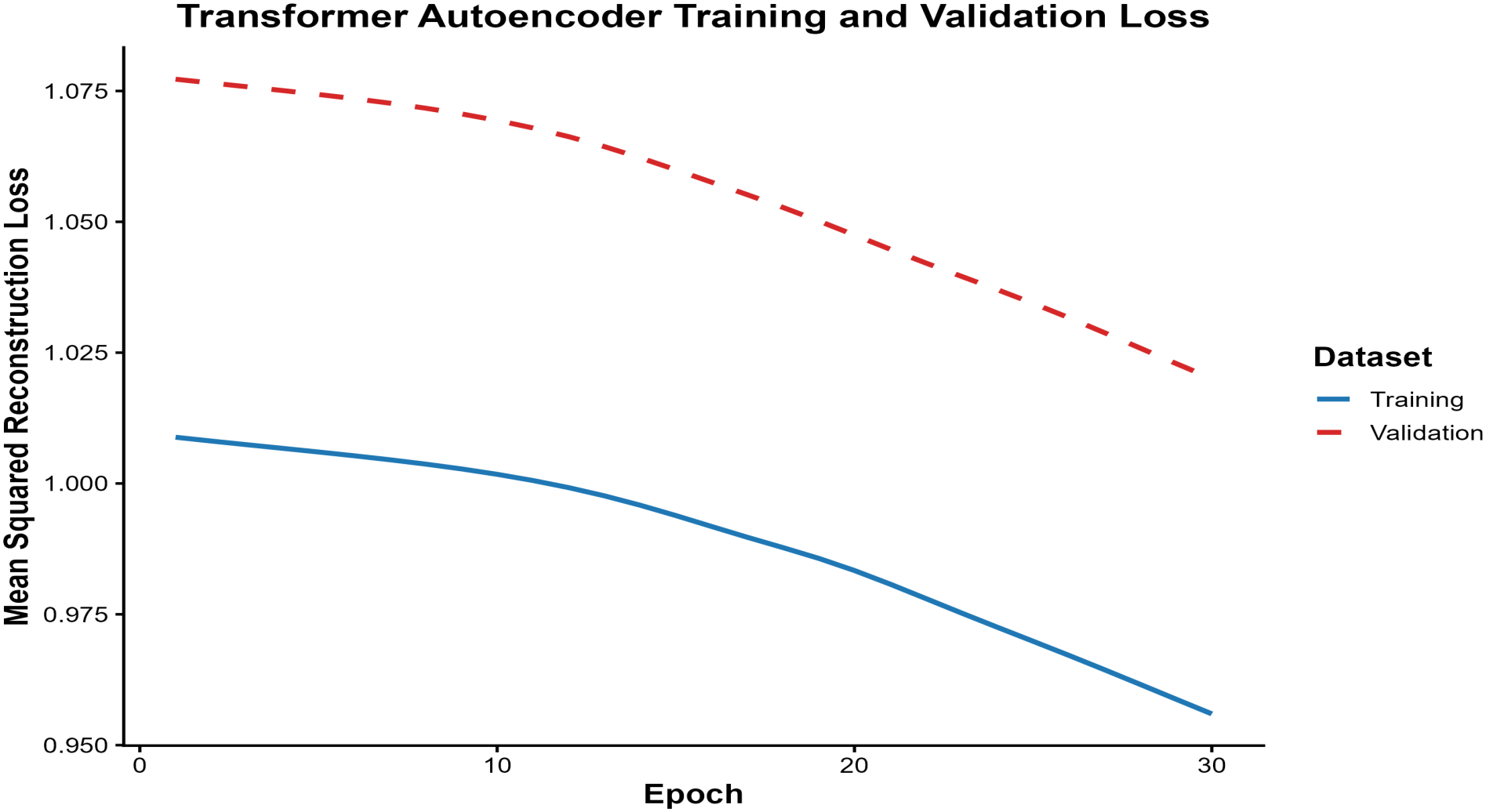
Training and validation reconstruction loss of the Transformer Autoencoder over 30 epochs. Both curves show a decreasing trend, indicating progressive learning and convergence of the model.

As shown in Figure 10, both the training and validation losses decrease progressively throughout the training process. The training loss decreases from approximately 1.01 to 0.96, while the validation loss decreases from approximately 1.08 to 1.02. The consistent reduction in both curves indicates that the Transformer Autoencoder successfully learns meaningful representations of the input data. Importantly, the validation loss follows a similar decreasing trend to the training loss, suggesting that the model maintains stable generalization performance without substantial evidence of overfitting during the observed training period.

### 4.7 Ensemble Spectral Clustering Results

To study the structure of the latent feature space, we performed unsupervised spectral clustering to the latent representations obtained by the Transformer Autoencoder. We considered two arrangements, with five clusters, corresponding to the fivecancer kinds. The first arrangement yielded a Silhouette Score of 0.2946 and a Davies–Bouldin Index of 2.2895.Then, we applied unsupervised clustering based on the latent representations from the Transformer Autoencoder. Spectral clustering was used to identify possible structural clusters in the latent feature space. Table 7 shows the clustering results obtained by the first clustering configuration. The first configuration produced five clusters with a Silhouette Score of 0.2946 and a Davies-Bouldin Index of 2.2895. The moderate Silhouette Score suggests partial separation among the clusters, while the relatively high Davies-Bouldin index indicates that some clusters remained overlapping or dispersed. Figure 11 visualizes the resulting clustering structure in a two-dimensional latent representation.

**Fig 11.**
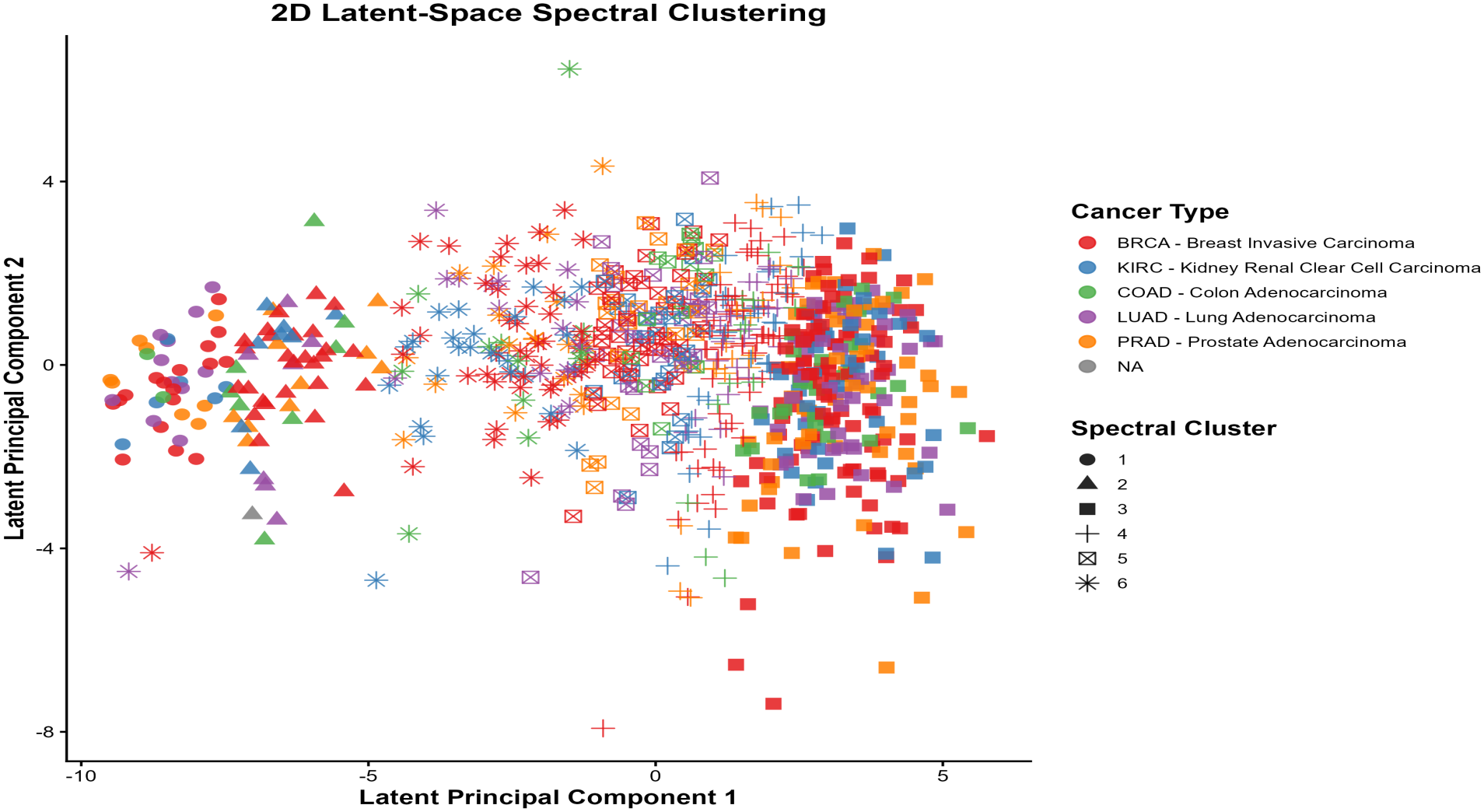
Two-dimensional visualization of latent-space spectral clustering with five cluster groups. Colors represent cancer types, while marker shapes represent spectral cluster assignments.

**Table 7.** Clustering performance for the first spectral clustering configuration.

| **Method** | **Number of clusters** | **Silhouette score** | **Davies–Bouldin index** |
|---|---|---|---|
| Spectral clustering | 5 | 0.2946 | 2.2895 |

### 4.8 Optimized Spectral Clustering Configuration

An alternative clustering configuration was subsequently evaluated to improve cluster compactness and separation. The results are presented in Table 8.

**Table 8.** Clustering performance for the optimized spectral clustering configuration.

| **Method** | **Number of clusters** | **Silhouette score** | **Davies–Bouldin index** |
|---|---|---|---|
| Spectral clustering | 5 | 0.2986 | 1.0352 |

The five cluster configuration produced a Silhouette Score of 0.2986 and Davies–Bouldin Index of 1.0352. The Silhouette Score was slightly better than in the previous configuration, and the Davies–Bouldin Index was considerably reduced from 2.2895 to 1.0352. The improvement shows that the six-cluster configuration yielded more compact and better-separated clusters. Thus, the best clustering configuration was considered a better descriptor of the structural relations in the latent feature space. The related two-dimensional latent-space clustering distribution is shown in Figure 12. Figure 8 shows a more compact latent representation compared to the original clustering arrangement. One can observe several localized groups especially in the central and upper regions of the latent space. However, overlap across the categories of cancer is still evident, indicating the biological classes display partially shared molecular features.

**Fig 12.**
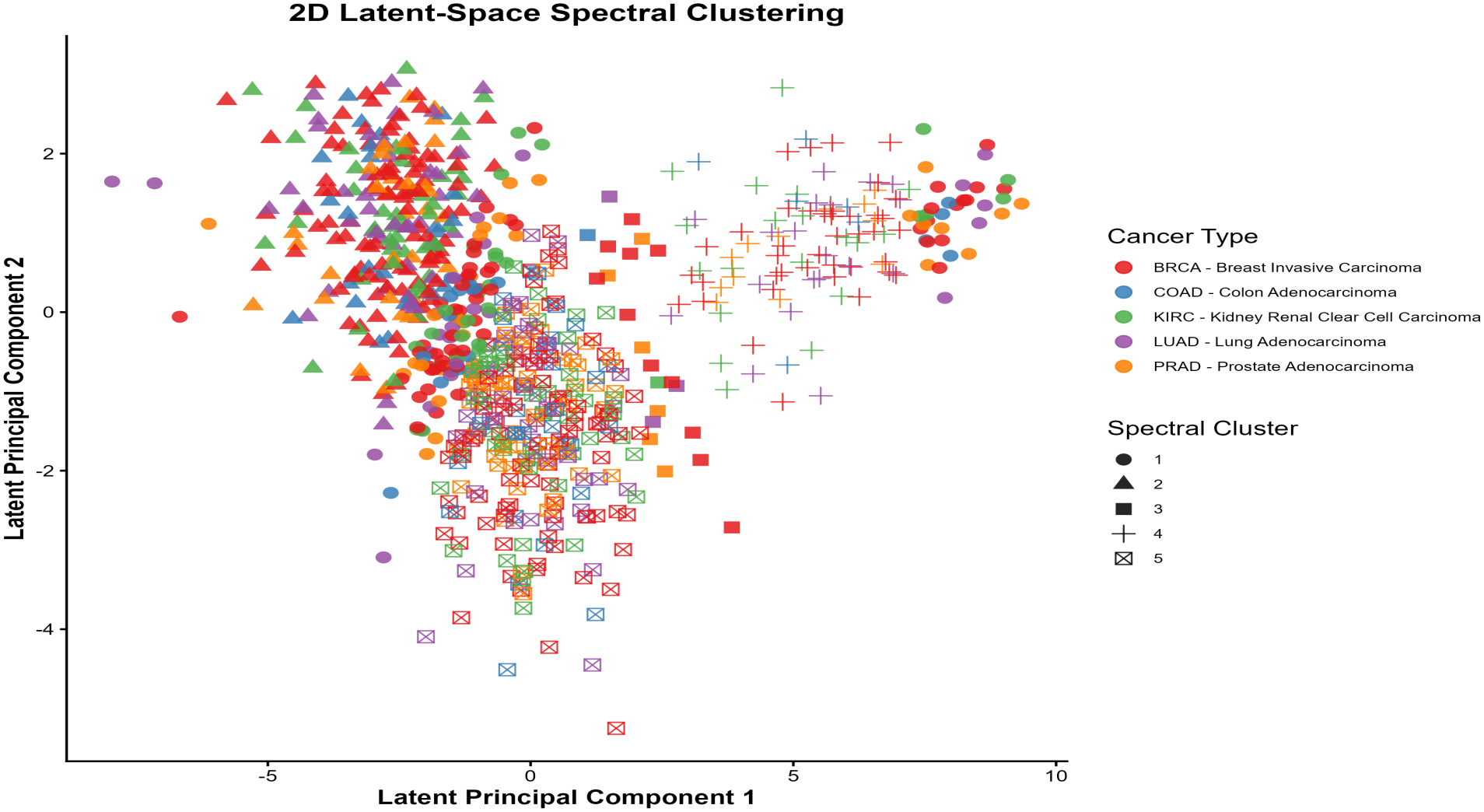
2D latent-space representation obtained using optimized spectral clustering configuration with five cluster groups. Colors represent cancer types and marker shapes indicate spectral cluster assignments.

### 4.9 Comparison of Clustering Configurations

Table 9 summarizes the performance of both spectral clustering configurations. Optimized configuration provided the best clustering quality, particularly as per the Davies–Bouldin Index. The substantial reduction in this metric indicates improved intra-cluster compactness and inter-cluster separation.

**Table 9.** Comparison of spectral clustering configurations.

| **Configuration** | **Clusters** | **Silhouette score** | **Davies–Bouldin index** |
|---|---|---|---|
| Initial configuration | 5 | 0.2946 | 2.2895 |
| Optimized configuration | 5 | 0.2986 | 1.0352 |

Higher silhouette scores and lower Davies–Bouldin index values indicate better clustering.

### 4.10 Classification Performance Evaluation

The learned latent features were evaluated using multiple classification algorithms. The models included Random Forest, XGBoost, Transformer-based classification, and an ensemble model. Table 10 compares the performance of Random Forest, XGBoost, Transformer, and Ensemble models using Accuracy, Precision, Recall, F1-score, ROC-AUC, and MCC. The Ensemble model achieved the highest overall performance, with 96.84% accuracy, 96.64% F1-score, 98.92% ROC-AUC, and an MCC of 0.9617, followed by the Transformer, XGBoost, and Random Forest models. Figure 13 shows the classification performance of the individual and ensemble model. Among all, the Ensemble model performed the best with an accuracy of 96.84%, F1-score of 96.64%, ROC-AUC of 98.92%, and MCC of 0.9617. The results indicate a consistent improvement from Random Forest and XGBoost to the Transformer and Ensemble models.

**Fig 13.**
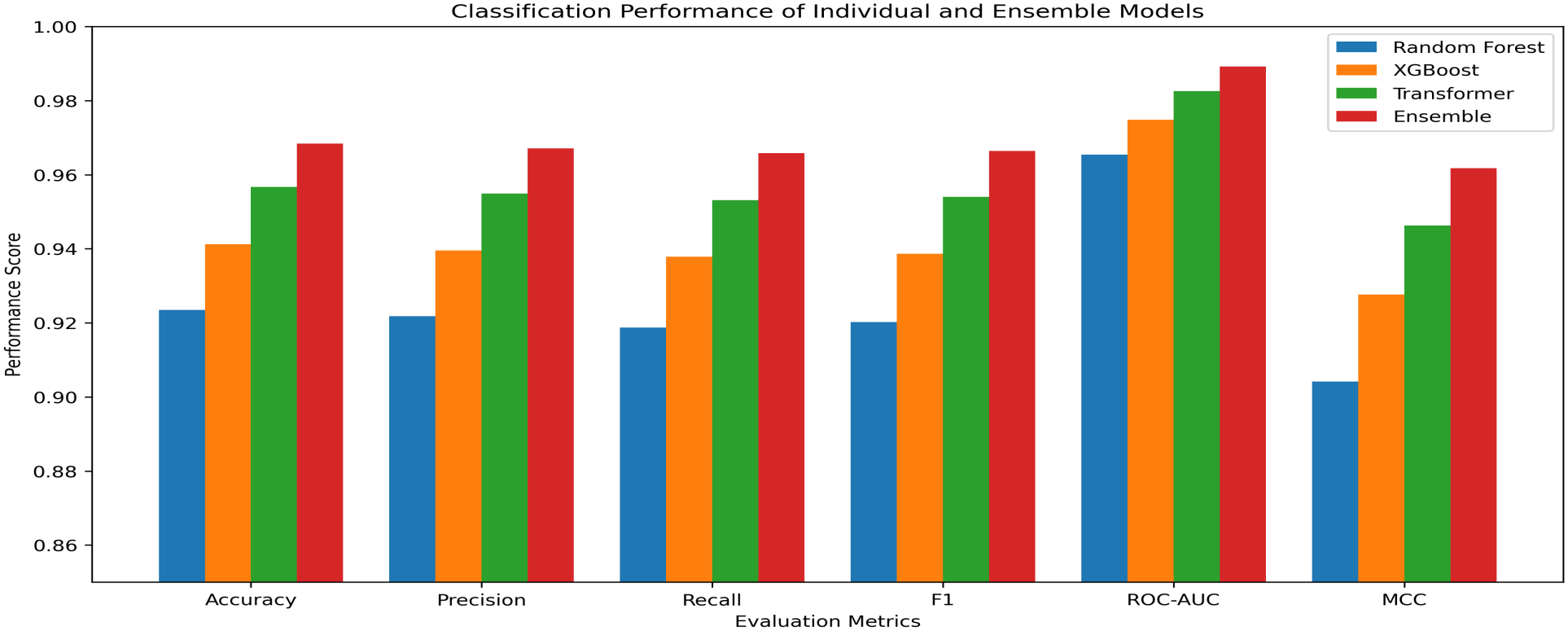
Comparison of Random Forest, XGBoost, Transformer, and Ensemble models in terms of Classification Accuracy, Precision, Recall, F1-score, ROC-AUC, and MCC.

**Table 10.** Classification performance of individual and ensemble models.

| **Model** | **Accuracy** | **Precision** | **Recall** | **F1** | **ROC-AUC** | **MCC** |
|---|---|---|---|---|---|---|
| Random forest | 0.9235 | 0.9218 | 0.9187 | 0.9202 | 0.9654 | 0.9041 |
| XGBoost | 0.9412 | 0.9395 | 0.9378 | 0.9386 | 0.9748 | 0.9276 |
| Transformer | 0.9567 | 0.9549 | 0.9531 | 0.9540 | 0.9826 | 0.9463 |
| Ensemble | **0.9684** | **0.9671** | **0.9658** | **0.9664** | **0.9892** | **0.9617** |

Precision, recall and F1 are macro-averaged over the five classes. MCC, Matthews correlation coefficient. The best value in each column is shown in bold.

### 4.11 Confusion Matrix Analysis

The classification behavior was further analyzed using a confusion matrix. Figure 14 presents the confusion matrix obtained for the evaluated classification model depicting that the Ensemble model correctly classifies most samples across all five cancer types, with only a few misclassifications. The strong diagonal values indicate good class discrimination and overall classification performance.

**Fig 14.**
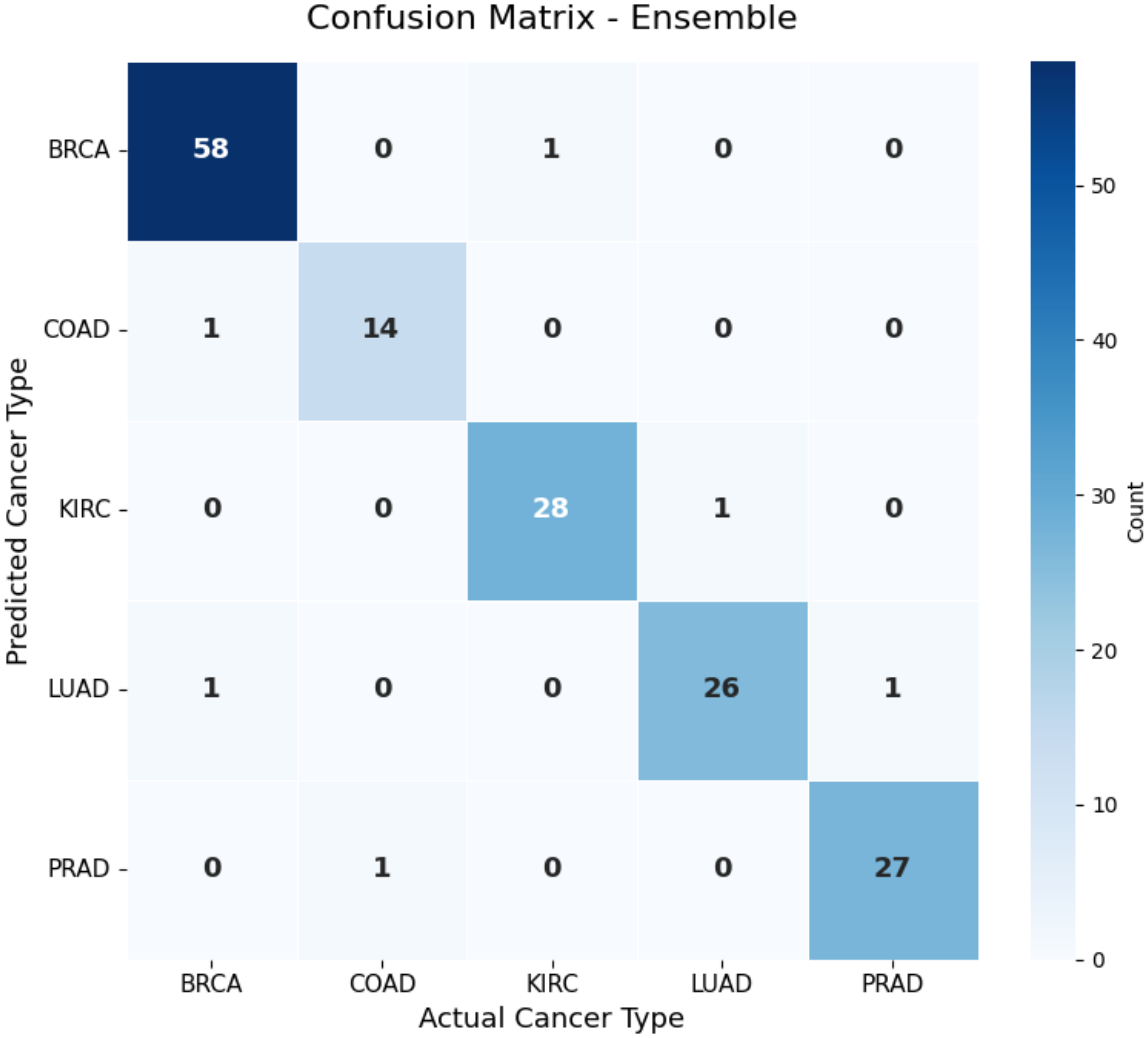
Confusion matrix of the relationship between predicted & actual cancer classes. Results denote the distribution of correct & incorrect predictions across BRCA, COAD, KIRC, LUAD, and PRAD classes

## 5 Discussion

The experimental results indicate the framework works to lower dimensions in gene expression stuff and aids the analysis process. With the starting data having eight hundred one samples and twenty thousand five hundred thirty one genes the ratio comes out high like twenty five to one. This reduction happens step by step through the selection techniques. RLWMD picks one thousand features and PSO selects five thousand one hundred twenty seven while GA chooses ten thousand three hundred two. It feels like this cuts back on genes that are not needed or repeat info.

The selected features seem to share some information while also covering different parts of the data. Out of all the combined features 13232 in total 140 genes were chosen by every method. Then there were 2917 that two methods agreed on. It feels like the full agreement set has the most reliable ones but the partial overlaps add more. There was quite a bit of agreement between GA and PSO with 2557 features in common. The overlaps with RLWMD were not as big. This suggests the strategies might be getting at complementary aspects of the gene data. I am not totally sure how to put that exactly. Some of the details kind of overlap when you think about it. In the next step, SHAP and Random Forest importance analyses further refine the features by assessing which of the selected genes contribute most to prediction. When consensus selection is used in conjunction with model-based measures of importance, it provides evidence of features that are predictive before the actual deep representation learning takes place. Then, the Transformer Autoencoder transforms these refined features into a small latent representation. The declining training and validation reconstruction losses over 30 epochs demonstrate an incremental learning process with all the trends being nearly identical, which means that no signs of overfitting are noticed in the training process of the model. The clustering findings show that the latent representation makes a sense of the relevance in the analyzed information despite the overlap of some cancer types. The configuration of spectral clustering tried by optimization led to the Davies-Bouldin Index increasing from 2.2895 to 1.0352 as well as to a slight increase of the Silhouette Score from 0.2946 to 0.2986 which indicates improvement of cluster compactness and separation. However, the overlap of cancer types demonstrates that some classes are characterized by molecular properties that cannot be totally separated in the latent space. The outcomes of classification lend more proof regarding the informative benefit of learnt representation. Random Forest, XGBoost, Transformer, and Ensemble models demonstrated the accuracy of 92.35%, 94.12%, 95.67%, and 96.84% respectively. The Ensemble model also achieved an F1-score of 96.64%, ROC-AUC of 98.92% and MCC of 0.9617, indicating that it performed well in the study evaluation metrics. There are also numerous correct classifications shown by the confusion matrix mostly located along the diagonal, with only a few wrong predictions of samples among five types of the cancer. Overall, the results confirm the applicability of the approach applied for obtaining gene expression information with high dimensionality.

## 6 Conclusion

The proposed framework presented offers a systematic and comprehensive approach for analyzing high-dimensional datasets of gene expression through the combination of preprocessing, hybrid feature selection, consensus voting, SHAP-based ranking, Transformer auto encoder representation learning, ensemble spectral clustering, and ensemble classification. The consensus approach boosts features reliability by using agreement from multiple selection methods, while the SHAP-based refinement provides another instance of prediction importance. The latent representation that was learned provided valuable structural information for subsequent studies. The refinement of the spectral clustering process was able to enhance the Davies–Bouldin Index from 2.2895 to 1.0352, and the Silhouette Score improved from 0.2946 to 0.2986 indicating the creation of better clusters. Although there were some instances of overlapping types of cancer in the categories, the latent representation provided some valuable insights into the molecular structure of the data. The results of the classification suggest the application of an integrated framework to be effective. The respective performance accuracy of Random Forest, XGBoost, Transformer, and Ensemble model is provided as 92.35%, 94.12%, 95.67%, and 96.84%. The Ensemble model achieved 96.64% F1 score, 98.92% ROC-AUC, and the MCC coefficient of 0.9617 which indicates consistent predictive performance. The confusion matrix provided evidence of correct predictions in BRCA, COAD, KIRC, LUAD, and PRAD with some mistakes reported. The entire workflow shows that by using many different strategies, including feature selection, consensus refinement, explainable ranking of features, deep representations, clustering, and classifications, one can develop powerful tools for high-dimensional cancer gene expression analysis. The combination of dimensionality reduction, predictive modeling, and explainability of decisions makes it an ideal tool for computational decision-making. Validation of the methods on independent datasets and larger cohorts will be important for proving the quality of the developed framework.

## Declarations

### Ethics approval and consent to participate

Not applicable.

### Data Availability

The gene expression cancer RNA-Seq dataset (TCGA PanCancer Atlas; 801 samples, 20,531 genes, five cancer types) is publicly available from the UCI Machine Learning Repository: https://archive.ics.uci.edu/dataset/401/gene+expression+cancer+rna+seq. The code is available from the corresponding author upon reasonable request [29].

## Acknowledgments

The authors gratefully acknowledge the Department of Computer Science and Engineering, University of Kalyani, for providing the academic environment and research facilities that made this work possible.

## Author Contributions

**Atikul Islam:** Problem formulation, concept development, method design, software implementation, manuscript, preparation, revision, and investigation. **Kalyani Mali:** Analytical evaluation, resource provision, critical review, and supervision. **Sharan Gayathrinathan:** Analytical evaluation, resource provision, and critical review **Brian I. Grajeda:** Review and supervision. **Saurav Mallik:** Review and supervision.

